# Multi-Omics Profiling Reveals Coordinated RNA–Protein Networks Following ETI Therapy in Pediatric Cystic Fibrosis

**DOI:** 10.64898/2026.12.07.771967

**Authors:** Hazel Ozuna, Diego M. Moncada Giraldo, Rabindra M. Tirouvanziam, Mahesh K. Shrestha, Irina Miralda Molina, Samantha L. Durfey, Santiago Partida-Sanchez, Rodney D. Britt, Shahid Sheikh, Bum-Yong Kang, Benjamin T. Kopp

**Affiliations:** Center for Perinatal Research, The Abigail Wexner Research Institute at Nationwide Children’s Hospital, Columbus, OH USA; Center for Cystic Fibrosis and Airways Disease Research (CF-AIR), Department of Pediatrics, Emory University School of Medicine, Atlanta, GA, USA; Center for Microbe and Immunity Research, The Abigail Wexner Research Institute at Nationwide Children’s Hospital, Columbus, OH USA; Cedars Sinai Health Sciences University, Los Angeles, CA USA; Pulmonary Medicine, Nationwide Children’s Hospital, Columbus, OH USA; Department of Pediatrics, The Ohio State University, Columbus, OH USA

**Author notes:** To whom correspondence should be addressed: Benjamin Kopp, Nationwide Children’s Hospital, 700 Children’s Drive, Columbus OH, 43215. <u>Author contributions:</u> BTK conceptualized the study. HO performed data analysis and manuscript writing. SPS, and BTK secured funding and performed study design. DMMG, RMT, RB, SS, BK, IM and SLD contributed to analysis and editing.

**Keywords:** cystic fibrosis, inflammation, proteomics, ETI, transcriptomics

## Abstract

**Background:** Elexacaftor/tezacaftor/ivacaftor (ETI) improves clinical outcomes in people with cystic fibrosis (CF), but its effects on systemic transcriptional programs and coordinated transcript–protein relationships remain uncharacterized. The goal of the study was to evaluate whole blood transcriptomic changes and integrate molecular responses following ETI initiation in a pediatric CF cohort.

**Methods:** The transcriptomic analysis included 12 pediatric participants with CF sampled before and three months after ETI initiation and nine healthy controls (HC). Unpaired analyses compared CF with HC at each time point, and paired analysis assessed changes after ETI. We used pathway enrichment to characterize transcriptional changes and DIABLO to integrate transcriptomic and previously published proteomic data from six participants with CF and six HC. Exploratory IntLIM analyses tested whether transcript–protein associations varied by treatment status or sweat chloride category.

**Results:** As previously shown, ETI resulted in clinical benefits as demonstrated by a mean increase in FEV₁ percent predicted from 96.1 to 102.0 (p = 0.0116), and BMI z-score from 0.10 to 0.46 (p = 0.0042). However, global transcriptomic profiles showed substantial overlap across all three groups. Differential gene expression analysis identified 14 significantly (adjusted p-value ≤ 0.05) expressed genes for CF-Pre ETI vs HC, 26 genes for CF-Post ETI vs HC, and 52 genes for CF-Pre vs CF-Post. Pathway analyses identified shifts in cell-cycle and metabolic pathways, increased enrichment of RNA-processing pathways, and post-treatment differences in immune and cell adhesion pathways relative to HC. Multi-omics integration linked five transcripts differentially expressed after ETI initiation (AOAH-IT1, SLC51A, MIR548E, LOC100288069, and KIR2DL4) to proteins enriched in pathways related to leukocyte trafficking, cytokine signaling, cell survival, and tissue remodeling. All but six transcript–protein correlations were positive, suggesting that transcript and protein abundances in this network generally varied together across samples. Exploratory analyses suggested that associations involving HGF and S100A12 varied by sweat chloride category, while differences by treatment status reached only nominal significance.

**Conclusion:** Early clinical improvement after ETI was accompanied by changes in specific transcriptional pathways despite substantial overlap in global expression profiles and continued differences from HCs. The integrated network links these transcriptional changes to circulating proteins involved in immune signaling and tissue remodeling, identifying candidate molecular markers of ETI response for independent validation.

## Introduction

Cystic fibrosis (CF) is caused by variants in the cystic fibrosis transmembrane conductance regulator (CFTR) gene and is characterized by impaired ion transport, chronic infection, and inflammation^1,2^. The introduction of elexacaftor/tezacaftor/ivacaftor (ETI) has substantially improved clinical outcomes by partially restoring CFTR activity, increasing body mass index (BMI)^3-8^, improving lung function, and reducing pulmonary exacerbations^9,10^. These advances have shifted attention toward understanding the biological abnormalities that persist during treatment, including whether improved CFTR function is accompanied by broader restoration of immune homeostasis.

The inflammatory consequences of CF extend beyond the airways and are reflected in circulating immune cells and soluble mediators. Previous work^11^ demonstrated that ETI treatment was associated with reductions in circulating inflammatory cytokines and changes in peripheral-blood immune cell composition. More recent longitudinal studies have likewise reported sustained decreases in systemic inflammation, with changes in several markers associated with improvements in lung function^12-15^. However, responses differ across inflammatory mediators, time points, and patient subgroups, and residual abnormalities can remain despite substantial clinical benefit. These observations support a distinction between reduced inflammatory burden and complete restoration of systemic immune homeostasis.

Molecular profiling provides an opportunity to examine these responses beyond individual inflammatory markers. In our previous plasma proteomics study^16^, we characterized inflammatory pathways associated with CF and their responses to ETI, providing a foundation for investigating the systemic effects of CFTR modulation. Transcriptomic analysis can extend these observations by identifying changes in peripheral-blood gene expression and the biological programs associated with treatment. Recent pediatric studies have also begun to characterize systemic transcriptional and protein responses to ETI, underscoring the relevance of examining molecular responses during childhood^14,17,18^. An important remaining question is how treatment-associated transcriptional changes relate to circulating protein networks and to differences between children with CF and healthy controls.

Integrating blood transcriptomics with plasma proteomics offers complementary perspectives on the systemic response to ETI. Gene expression profiles capture transcriptional states within circulating cells, whereas plasma proteins reflect soluble signals arising from multiple cellular and tissue sources. Examining associations across these molecular layers may identify coordinated pathways that are less apparent when each dataset is considered independently. In a paired longitudinal design, this approach can characterize within-participant changes following treatment, while comparisons with healthy controls provide a reference for evaluating which disease-associated differences diminish and which remain detectable.

In this study, we characterized peripheral-blood transcriptional profiles in children and young adults with CF before and after ETI initiation and compared these profiles with those of healthy controls. We integrated the transcriptomic data with previously published plasma proteomic measurements from the same participants to identify associated transcript–protein networks and enriched biological pathways. Our objectives were to define transcriptional differences associated with CF, determine the changes associated with ETI treatment, and assess residual differences relative to healthy controls. Together, these analyses were designed to clarify the extent and coordination of systemic molecular responses to ETI during childhood.

## Methods

### Human Subjects

Human subjects were recruited as approved by the Institutional Review Board of Nationwide Children’s Hospital (IRB16-01020). All experiments were performed in accordance with relevant guidelines and regulations. Study subjects provided written informed consent for procedures if of legal age, and children provided written informed assent, and a parent or guardian of any child participant provided informed consent on their behalf. Clinical information was recorded from clinic visits into a REDCap database for pediatric participants with cystic fibrosis before (CF-Pre) and after (CF-Post) initiation of ETI therapy and for non-CF controls (HC). Complete de-identified metadata is summarized in **Supplemental Table 1**.

### Bulk RNA Sequencing, Quality Control, and Read Alignment

Bulk RNA from whole blood was sequenced using the Illumina sequencing platform at the Emory Integrated Genomics Core. Sequencing read quality was assessed with FastQC before and after read processing. Paired-end reads were processed using fastp to remove adapter sequences, trim poly-G and poly-X tails, and filter reads shorter than 50 bases^19^. Processed reads were aligned to the human reference genome (GRCh38/hg38) using STAR^20^. Gene-level counts, including counts for long noncoding RNAs, were generated using HTSeq-count^21^ with GENCODE annotations.

### Differential Gene Expression Analysis

DESeq2 was used for differential gene expression analysis^22,23^ to compare HC, CF-Pre, and CF-Post. Low-abundance genes were filtered based on mean normalized counts. Comparisons of CF-Pre versus HC and CF-Post versus HC were analyzed as unpaired comparisons, whereas the CF-Post versus CF-Pre comparison accounted for participant pairing. P-values were adjusted for multiple testing using the Benjamini–Hochberg procedure. Differentially expressed genes were defined using an adjusted p-value ≤ 0.05 and an absolute log₂ fold change ≥ 1.2. The resulting analysis results were used to generate principal component analysis plots, hierarchical clustering heatmaps, and volcano plots with SRplot^24^. Gene expression data are provided in **Supplemental Table 2.**

### Transcriptomic Functional Enrichment Analysis

Functional enrichment analyses were performed through MetaCore^25^ with integration of Reactome and Gene Ontology (GO) to identify biological pathways and processes associated with transcriptomic differences. Overrepresentation analysis evaluated whether differentially expressed genes were enriched in curated pathways, process networks, and biological processes. Gene set enrichment analysis used the full ranked gene list for each comparison to assess coordinated changes within gene sets without restricting the analysis to differentially expressed genes. Enrichment results were visualized using SRplot^24^.

### Transcriptomic and Proteomic Integration

Transcriptomic and proteomic data, together with de-identified sample metadata, were uploaded to OmicsAnalyst^26^. Samples were matched across omics layers by participant and collection time point. For feature screening, linear models were fitted using limma with condition as a single factor and CF-Pre as the reference group. Features were screened using the all-contrasts ANOVA-style option and a nominal p-value cutoff of 0.05. These nominally significant features were used for exploratory analyses. *<u>Multiple co-inertia analysis (MCIA)</u>* was performed to examine shared patterns of variation across transcriptomic and proteomic datasets. Integrated sample scores and feature loadings were examined to characterize sample relationships and the contributions of individual features. *<u>Multivariate similarity</u>* between the two omics layers was assessed using the RV coefficient.

#### Cross-Omics Correlation Networks

Cross-omics networks were constructed in OmicsAnalyst^26^ using Spearman rank correlations between transcriptomic and proteomic features. For the *DIABLO^27^ feature-selection* workflow, 20 features per component were selected from the first three components. Cross-omics associations were retained using an absolute correlation threshold of 0.5, with a maximum of 300 edges. Network tables were exported to Cytoscape^28^ for visualization. *<u>Condition-specific correlation</u>* networks were also generated to compare association patterns between CF-Pre and CF-Post samples. Features were selected using limma, and Spearman correlations were calculated separately within each condition. Networks were filtered using an absolute correlation threshold of 0.7 and a nominal p-value cutoff of 0.05, with a maximum of 2,000 edges. Correlation strength and statistical significance were displayed for each condition to facilitate comparison. *<u>Functional Analysis of Network Cross-Omics Features.</u>* Features represented in the DIABLO^27^-selected cross-omics network were analyzed using Reactome to identify enriched biological pathways. Network relationships were additionally displayed using a chord diagram.

#### Metadata-Dependent Cross-Omics Associations and Statistical Analysis

Pairwise Integration through Linear Modeling (IntLIM) in OmicsAnalyst^26^ was used to examine whether associations between transcriptomic and proteomic features differed across metadata-defined groups. Models included the predictor feature, the metadata variable, and their interaction. The interaction coefficient was used to assess whether the relationship between the predictor and outcome features varied by group. Associations were screened using a nominal interaction p-value cutoff of 0.05 and the platform’s 50% coefficient cutoff. The reference group was specified separately for each metadata analysis. Continuous variables are presented as mean ± SD and were compared using two-tailed paired t tests for CF metadata and unpaired t-test for HC via GraphPad Prism v10.1. Pathogen positivity is presented as n (%) and was compared using two-sided exact McNemar tests. P < 0.05 was considered statistically significant.

## Results

### Demographics

The study cohort included 16 pediatric people with cystic fibrosis (pwCF) and 9 non-CF participants. Demographic characteristics and clinical measurements collected before ETI initiation and three months after ETI are summarized in **Table 1**. Among pwCF, mean FEV₁ percent increased significantly from 96.1 ± 15.0 before ETI to 102.0 ± 15.5 after ETI (p-value = 0.0116). Mean BMI z-score also increased significantly, from 0.10 ± 0.71 to 0.46 ± 0.61 (p-value = 0.0042). In contrast, the mean number of pulmonary exacerbations per year did not change significantly, decreasing from 0.56 ± 1.09 before ETI to 0.47 ± 0.96 after ETI (p-value = 0.7304).

**Table 1.**
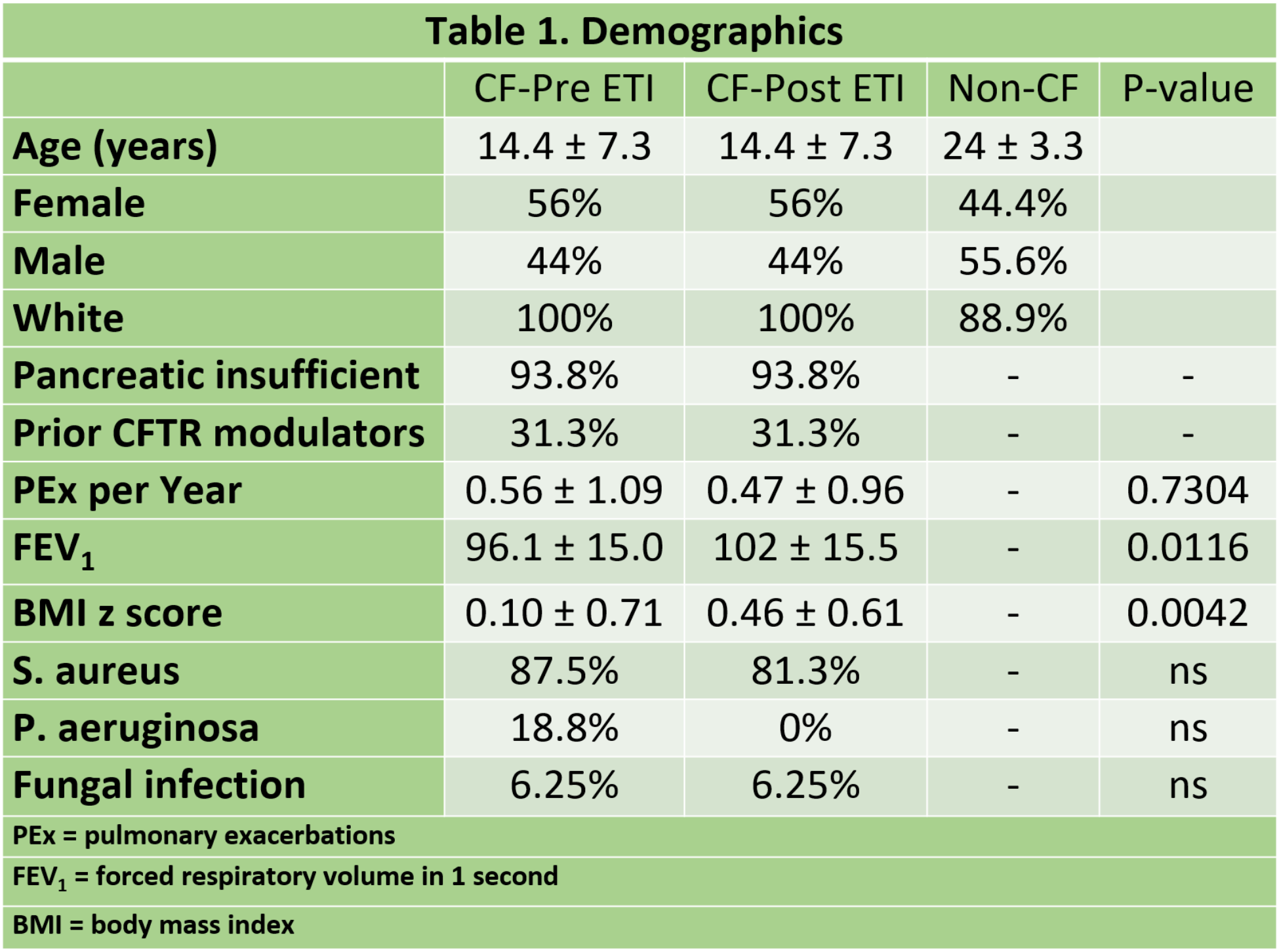
Demographic and clinical characteristics of the study cohort.

*Staphylococcus aureus* was detected in 14 of 16 participants (87.5%) before ETI and 13 of 16 participants (81.3%) after ETI. *Pseudomonas aeruginosa* detection decreased from three participants (18.8%) before ETI to no participants after ETI; however, this change was not statistically significant. Fungal infection was detected in one participant (6.3%) at both points. None of the changes in pathogen detection were statistically significant.

In **Figure 1** we summarized an overview of our approach. Transcriptomic changes associated with ETI were evaluated using a paired differential-expression analysis. RNA-sequencing data were then integrated with previously published proteomic data using DIABLO to identify coordinated multi-omic signatures. The resulting genes, proteins, pathways, and interaction networks were examined using enrichment analyses and network visualization to characterize the biological response to ETI.

**Figure 1.**
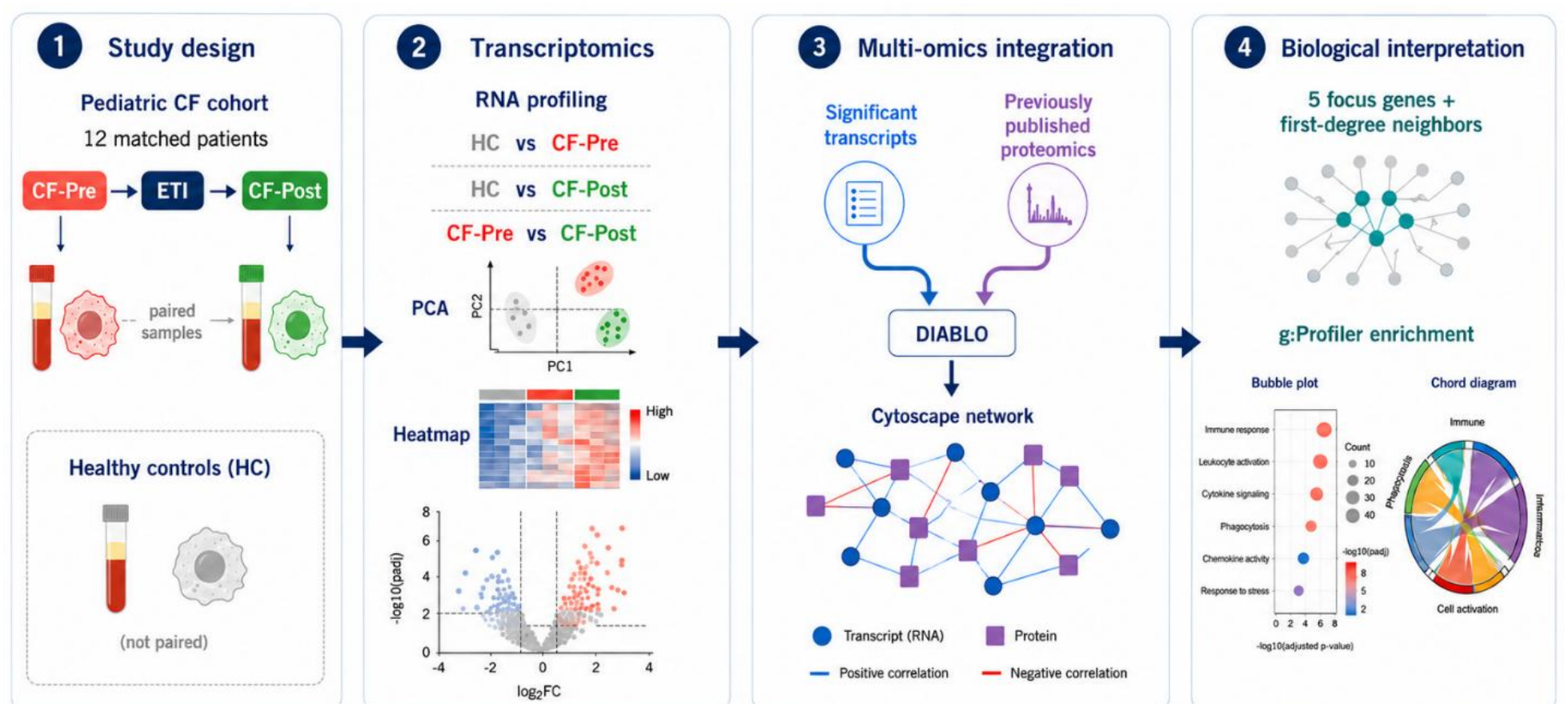
Overview of the study design and multi-omic analysis workflow. Paired samples were collected from 12 pediatric participants with cystic fibrosis before and after initiation of elexacaftor/tezacaftor/ivacaftor (ETI), with 9 healthy controls included for biological context. Transcriptomic changes associated with ETI were evaluated using a paired differential-expression analysis. RNA-sequencing data were then integrated with previously published proteomic data using DIABLO to identify coordinated multi-omic signatures. The resulting genes, proteins, pathways, and interaction networks were examined using enrichment analyses and network visualization to characterize the biological response to ETI.

### CF and healthy control groups exhibit limited global transcriptomic separation but distinct gene-level differences

In the unpaired analyses, principal component analysis (PCA) showed substantial overlap between the transcriptomic profiles of pwCF and HC at both study time points (**Figure 2a-b**). In the CF-Pre vs HC comparison, PC1 and PC2 explained 18.9% and 11.5% of the total variance, respectively. Similarly, in the CF-Post vs HC comparison, PC1 and PC2 accounted for 19.4% and 12.1% of the variance, respectively. Neither comparison demonstrated clear separation between the CF and HC groups along the first two principal components, and considerable within-group dispersion was observed.

**Figure 2.**
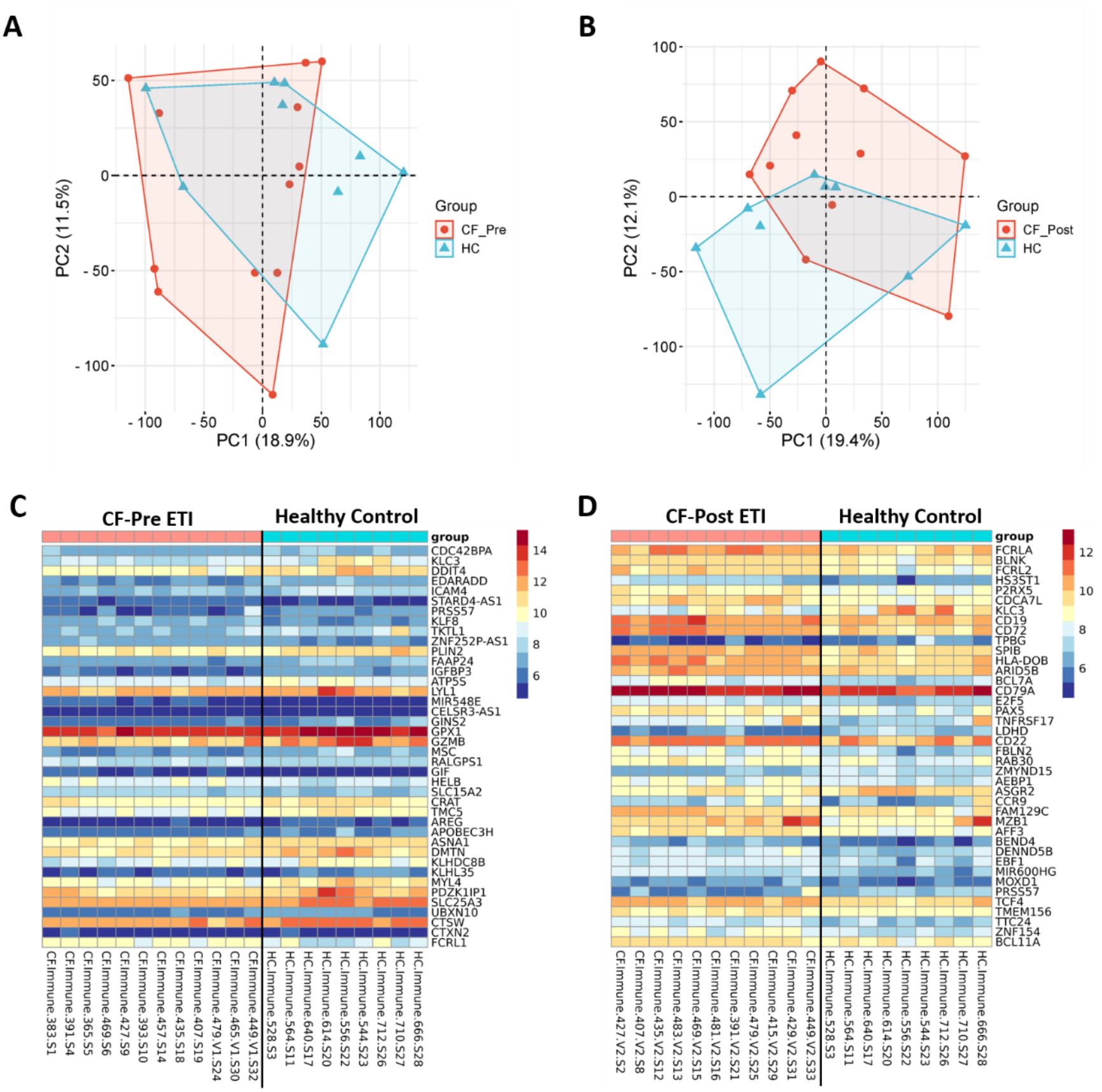
Unpaired comparison of transcriptomic profiles in pediatric cystic fibrosis and healthy control samples. Principal component analysis (PCA) of gene-expression profiles from healthy controls (HC; blue triangles) and people with cystic fibrosis (**A**) before ETI treatment (CF-Pre; red circles); or (**B**) after ETI treatment (CF-Post; red circles). The percentages on the axes indicate the variance explained by the first two principal components, and shaded polygons outline the distribution of each group. Heat maps show the expression patterns of selected genes in the unpaired CF-Pre vs HC (**C**) and CF-Post vs HC (**D**) comparisons. Columns represent individual samples, rows represent genes, and top row is the annotation bar which indicates study group. Colors represent [normalized/log-transformed expression], with warmer and cooler colors indicating higher and lower relative expression, respectively.

In line with the limited global separation, the heat maps revealed partial gene-specific expression heterogeneity in both unpaired comparisons (**Figure 2c-d**). The CF-Pre group had little difference from the HC group. However, the CF-Post group exhibited expression patterns that differed from those observed in HC participants; but patterns were not consistent across all participants. Collectively, these results indicate that CF and HC participants had broadly overlapping transcriptomic profiles, with heterogeneous gene-level differences occurring within subsets of participants.

Differential expression analysis identified a relatively small number of transcriptomic differences between the CF and HC groups (**Supplemental Figure 1**). Using an adjusted p-value ≤ 0.05, the CF-Pre vs HC comparison identified 14 differentially expressed genes (DEGs), including 4 upregulated and 10 downregulated genes (**Supplemental Figure 1a**). The CF-Post vs HC comparison identified 26 DEGs, including 5 upregulated and 21 downregulated genes. Overlap between the two DEG sets was limited, with 13 genes unique to the CF-Pre vs HC, 25 unique to the CF-Post versus HC, and only 1 shared between them (**Supplemental Figure 1b**). This limited overlap indicates that most transcriptomic differences between CF and HC were specific to ETI.

The volcano plots display genes according to their log₂ fold change and adjusted p-value, with thresholds of an adjusted p-value ≤ 0.05 and log₂ fold change ≥ 1.2 (**Figure 3, Supplemental Table 2**). Among the genes meeting both thresholds, MIR548E and STARD4-AS1 were downregulated in CF-Pre relative to HC (**Figure 3a**). In CF-Post vs HC, ERVH48-1, IL36A, TNFRSF17, and HS3ST1 were downregulated, whereas KLC3, LDHD, TPBG, and GIPC2 were upregulated (**Figure 3b**). Overall, **Figure 3** demonstrates that the transcriptomic differences between CF and HC were modest in number, showed limited overlap between time points, and predominantly reflected lower gene expression in the CF groups.

**Figure 3.**
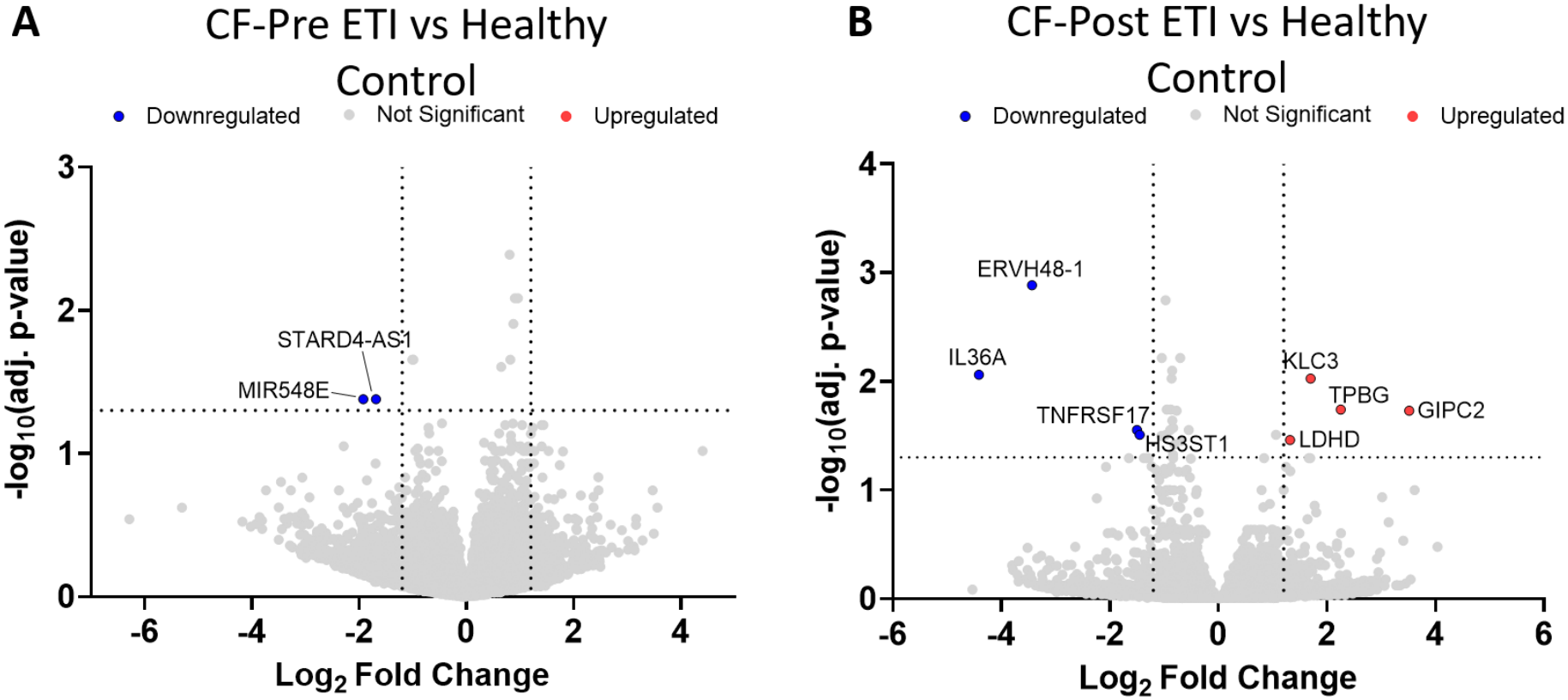
Differential expressed genes distribution and differentially expressed genes for unpaired analyses. Volcano plots show differential expression in the unpaired CF-Pre vs HC (**A**) and CF-Post vs HC (**B**) comparisons. Each point represents a gene; red and blue indicate significantly upregulated and downregulated genes, respectively, whereas gray indicates genes that did not meet the significance criteria. Vertical dotted lines indicate the log₂ fold-change threshold (FC = 1.2), and the horizontal dotted line indicates the statistical significance threshold (p-adj = 0.05). Genes that met the criteria are labeled.

Paired analysis of CF-Pre vs CF-Post identified 52 differentially expressed genes, comprising 39 upregulated and 13 downregulated genes and 50 unique to CF-Post vs CF-Pre (**Supplemental Figure 1)**. Further, CF-Pre and CF-Post groups pointed out a substantial overlap in the PCA, indicating that ETI treatment was not associated with a pronounced cohort-wide shift along the first two principal components (**Figure 4a**). PC1 and PC2 explained 17.7% and 12.2% of the total transcriptomic variance, respectively. Considerable dispersion remained within both groups, with several samples located at the periphery of the group distributions.

**Figure 4.**
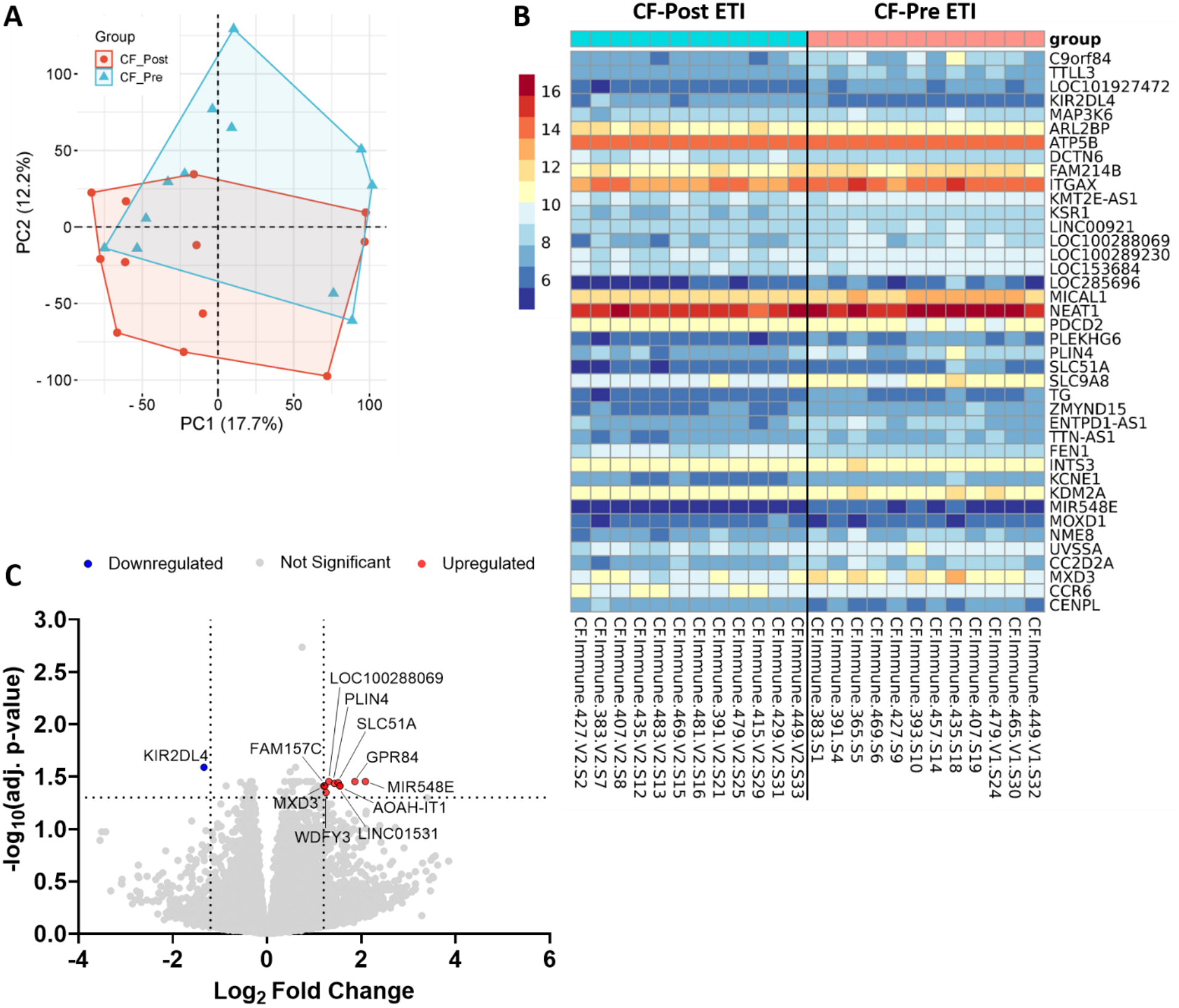
Paired transcriptomic analysis before and after ETI treatment in pediatric cystic fibrosis. Principal component analysis (PCA) depicts global gene-expression profiles from matched cystic fibrosis samples collected before (CF_Pre; blue triangles) and after (CF_Post; red circles) ETI treatment (**A**). Shaded polygons outline the distribution of each group, and axis labels indicate the percentage of total variance explained by the first two principal components. The heat map shows normalized expression of selected genes across matched CF_Pre and CF_Post samples (**C**). Columns represent individual samples, rows represent genes, and the top annotation identifies treatment status. Warmer and cooler colors represent higher and lower expression values, respectively. The volcano plot displays results from the paired differential-expression analysis (**B**). Each point represents a gene; red and blue indicate significantly upregulated and downregulated genes, respectively, while gray indicates genes that did not meet the significance criteria. Vertical dotted lines indicate the log₂ fold-change threshold, and the horizontal dotted line indicates the statistical-significance threshold. Selected genes are labeled. ETI, elexacaftor/tezacaftor/ivacaftor; PC, principal component; FC, fold change.

The heat map further demonstrated gene- and participant-specific expression patterns across the paired samples (**Figure 4b**). Although expression differences were apparent for individual transcripts, CF-Pre and CF-Post samples did not form uniformly distinct expression groups, suggesting heterogeneity in the transcriptional response to ETI. Although we observed limited global separation, paired differential-expression analysis (**Supplemental Table 2**) identified a subset of genes that met the specified fold-change (FC ≥ 1.2) and significance (p-value ≤ 0.05) thresholds. This subset of differentially expressed genes included KIR2DL4, FAM157C, MXD3, LOC100288069, PLIN4, SLC51A, GPR84, MIR548E, and LINC01531 (**Figure 4c**).

### Pathway-level analysis reveals partial normalization and persistent dysregulation following ETI

A summary of biological pathways altered in CF before and after ETI treatment is shown in **Table 2** and depicted in **Supplemental Figures 2-3 (Supplemental Table 3)**. The table summarizes baseline CF-associated abnormalities, their response to ETI, and abnormalities that remained after treatment. Interpretations indicate whether each biological theme showed evidence of normalization, partial normalization, persistence, or emergence following ETI. At CF baseline, innate immunity, adaptive immunity and cell adhesion related pathways were increased. Specifically upregulated pathways included phagocytosis, IL-10 and IL-4 signaling, and WNT signaling pathways. Downregulated pathways included cell cycle pathways, including DNA replication and G1/S transition. Metabolism related pathways such as mitochondria function were altered before ETI. Treatment with ETI partially restored cell cycle and metabolism related pathways and increased RNA processing pathways. Residual abnormality in CF following ETI treatment included reduced innate immunity, adaptive immunity, and cell adhesion pathways compared to HC. In contrast cell cycle and metabolism were increased and RNA Processing pathways remained increased in CF Post-ETI. ETI was associated with pathway-specific transcriptional changes, with immune and cell-adhesion pathways still differing from healthy controls after treatment.

**Table 2.**
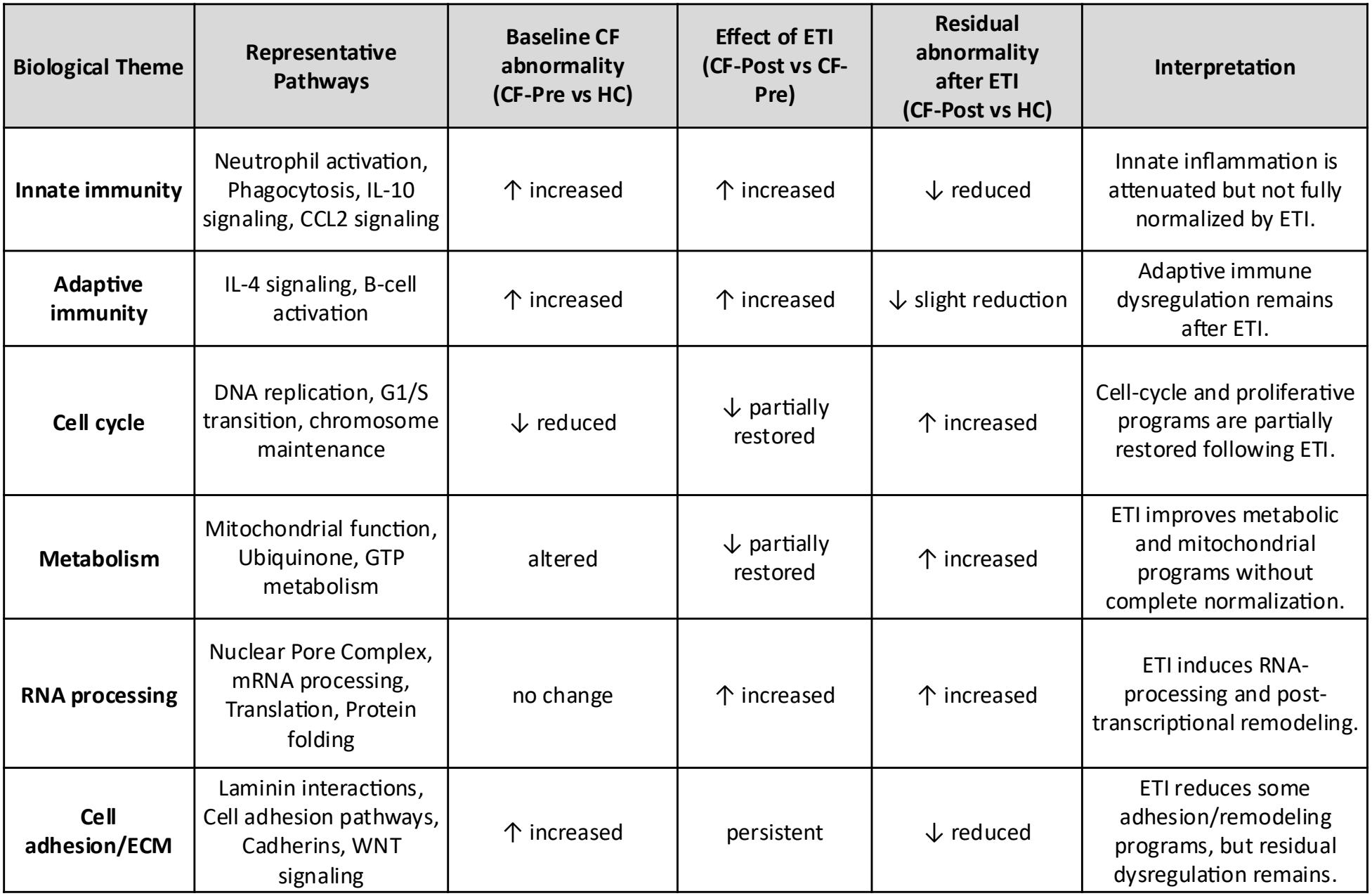
Effect of ETI on the CF Blood Transcriptome.

### Integrated transcriptomic and proteomic networks highlight immune signaling and tissue remodeling in CF

Transcriptomic sample data of participants in this study were matched with paired proteomic data previously published ^16^. A total of 6 CF (Pre/Post) and 6 HC were matched. We used a supervised, multi-omics integration analysis to identify RNA–protein relationships associated with ETI treatment (**Figure 5a**) with DIABLO network analysis in OmicsAnalyst.

**Figure 5.**
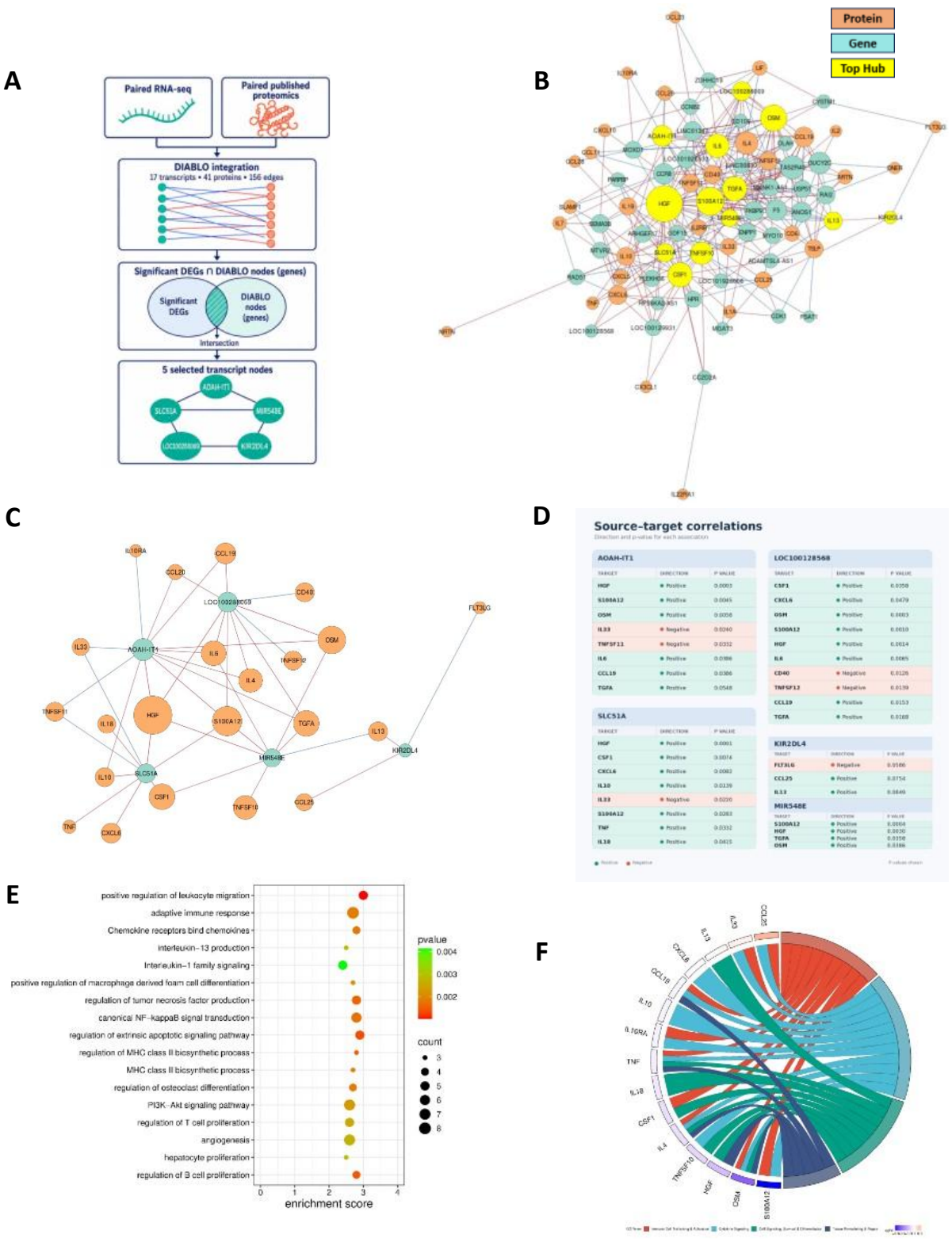
DIABLO-based integration identifies coordinated transcriptomic–proteomic networks associated with ETI treatment. (**A**) Workflow for integrating paired RNA-sequencing data with paired, previously published proteomic data using DIABLO. The integrated network contained 17 gene nodes, 41 protein nodes, and 156 cross-omic edges. DIABLO gene nodes were intersected with significant differentially expressed genes (DEGs), identifying five genes— *AOAH-IT1, SLC51A, MIR548E, LOC100288069,* and *KIR2DL4*—for subsequent network analysis. (**B**) Integrated gene–protein network generated from the DIABLO analysis. Gene and protein nodes are shown in teal and orange, respectively, and yellow nodes indicate highly connected hubs. Edges represent [positive and negative associations/correlations], with red and blue indicating [define direction]. (**C**) Subnetwork containing the five selected genes and their associated protein nodes. (**D**) Functional enrichment analysis of proteins connected to the five selected genes. Dot position indicates enrichment score, dot size represents the number of proteins associated with each term, and color represents the enrichment (p)-value. (**E**) Chord diagram connecting representative proteins from the selected subnetwork to enriched biological themes, including immune-cell trafficking and activation, cytokine signaling, cell signaling/survival/differentiation, and tissue remodeling and repair. ETI, elexacaftor/tezacaftor/ivacaftor; DEG: differentially expressed gene; DIABLO: Data Integration Analysis for Biomarker discovery using Latent cOmponents.

The resulting integrated network contained 17 gene nodes, 41 protein nodes, and 156 cross-omic edges and was then taken to Cytoscape software for annotation and further analysis. The final integrated network (**Figure 5b**) showcased several signaling nodes (highlighted in yellow), including SLC51A, AOAH-IT1, OSM, IL6, HGF, CSF1, S100A12, TNFSF10, TGFA, IL13, KIR2DL4, MIR548E and LOC100288069. These top nodes were crossed referenced with the transcriptomic DEGs (**Figure 4c**). Intersection of the DIABLO top gene nodes with the significant DEG set identified five genes: AOAH-IT1, SLC51A, MIR548E, LOC100288069, and KIR2DL4. The subnetwork centered on these genes included proteins involved in inflammatory signaling, immune-cell recruitment, growth-factor activity, and tissue responses (**Figure 5c**). AOAH-IT1, SLC51A, MIR548E, and LOC100288069 were embedded within a densely interconnected portion of the network, whereas KIR2DL4 occupied a more peripheral region connected with IL13 and FLT3LG.

The direction of the interaction between these genes nodes (source) and proteins nodes (target) indicates the correlation of transcript to protein. A positive direction correlation between gene node and protein node indicated that both transcript and protein increased or both decreased. A negative direction correlation indicates that while transcript increased, protein decreased (opposite outcomes) or the transcript decreased while protein increased. The correlations of source to target are summarized in **Figure 5d**. Most interactions had positive correlations, except for 6 source-target pairs (**Figure 5d**, highlighted in red). The source target pairs of AOAH-IT1 with IL-33 or TNFSF11, SLC51A with IL-33, LOC100288069 with CD40 or TNFSF12, and KIR2DL4 with FLT3LG had negative correlations. This indicates that transcript and protein abundances generally varied together across samples, with inverse patterns limited to specific pairs.

Functional enrichment of proteins associated with the five selected genes identified processes related to leukocyte migration, adaptive immune responses, chemokine-receptor interactions, interleukin signaling, macrophage differentiation, tumor-necrosis-factor regulation, canonical NF-κB signaling, MHC class II biosynthesis, PI3K–Akt signaling, lymphocyte proliferation, angiogenesis, and hepatocyte proliferation (**Figure 5e**). Mapping representative proteins to broader biological themes demonstrated extensive connections with immune-cell trafficking and activation, cytokine signaling, cell signaling and survival, and tissue remodeling and repair (**Figure 5f).** Together, these findings suggest that the five transcripts differentially expressed after ETI are part of a broader pattern of molecular variation involving leukocyte trafficking, cytokine signaling, cell survival, and tissue remodeling.

### Exploratory analysis of metadata-dependent transcript–protein interactions

To further investigate treatment-associated differences in transcript–protein relationships, exploratory pairwise integration was performed using IntLIM to identify associations that differed in CF before and after ETI. Three HGF-centered interactions met the nominal significance threshold (P < 0.05; Supplementary Figure 4). These included HGF–LOC100288069 (interaction coefficient = 527.584, p-value = 0.0288, FDR = 0.1495), HGF–LINC01347 (interaction coefficient = 370.183, p-value = 0.0158, FDR = 0.1311), and HGF–DISC1 (interaction coefficient = 151.006, p-value = 0.0409, FDR = 0.1772). Condition-stratified regression plots showed stronger positive transcript–protein relationships in CF-Pre relative to CF-Post. However, none of the interactions remained statistically significant following FDR correction. Notably, HGF–LOC100288069 and HGF–LINC01347 were also represented in the CF-Pre group cross-omics correlation network (**Figure 5c**), suggesting convergent evidence, although exploratory, of treatment-associated differences in HGF-centered molecular coordination.

Transcript–protein relationships were observed to differ based on Sweat chloride metadata. IntLIM analyses were performed across negative (<30), intermediate (30-60), and positive (>60) sweat chloride value categories. Initial analysis did not adjust for condition, and five nominally significant interactions were identified across the three pairwise comparisons (**Supplementary Figure 5**). In the intermediate versus negative comparison, S100A12–LINC01347 (interaction coefficient = 276.394, p-value = 0.0026, FDR = 0.0310) and S100A12–LOC100288069 (interaction coefficient = 479.520, p-value = 0.0036, FDR = 0.0310) remained significant following FDR correction. In the intermediate versus positive comparison, nominally significant interactions were observed for HGF–ADAMTSL4-AS1 (p-value = 0.0406, FDR = 0.2266) and HGF–CC2D2A (p-value = 0.0406, FDR = 0.2266). Additionally, S100A12–AOAH-IT1 demonstrated a nominally significant interaction between the negative and positive categories (p-value = 0.0431, FDR = 0.3741).

To evaluate whether these associations persisted after accounting for condition, the analysis was repeated with condition as a covariate (**Supplementary Figure 6**). Seven nominally significant interactions were identified. Within the intermediate versus negative comparison, HGF–DISC1 remained significant after FDR correction (interaction coefficient = 152.736, p-value = 0.0014, FDR = 0.0348). S100A12–LINC01347 (p-value = 0.0083, FDR = 0.0692), S100A12–LOC100288069 (p-value = 0.0133, FDR = 0.0692), and HGF–ADAMTSL4-AS1 (p-value = 0.0231, FDR = 0.0857) retained nominal significance but did not meet the FDR threshold. HGF–ADAMTSL4-AS1 was also nominally significant in the intermediate versus positive comparison (p-value = 0.0339, FDR = 0.2936). In the negative versus positive comparison, HGF–MKNK1-AS1 (P = 0.0020, FDR = 0.0533) and HGF–LOC100288069 (P = 0.0198, FDR = 0.1716) were nominally significant.

Collectively, these analyses identified recurring HGF- and S100A12-centered transcript–protein associations across treatment condition and sweat chloride classifications. Given the small subgroup sizes and the inclusion of repeated observations from individual participants without explicit participant-level modeling, these findings were considered exploratory and hypothesis-generating.

Integration of the paired transcriptomic and proteomic datasets provided a proposed model of the molecular response associated with ETI therapy (**Figure 6**). Although the paired transcriptomic analysis indicated modest global remodeling, five significant DEGs: AOAH-IT1, SLC51A, MIR548E, LOC100288069, and KIR2DL4, were also identified as top gene nodes in the DIABLO network. These overlapping features connected the observed transcriptional changes to a broader network of proteins involved in immune-cell trafficking and activation, cytokine signaling, cell survival and differentiation, and tissue remodeling and repair.

**Figure 6.**
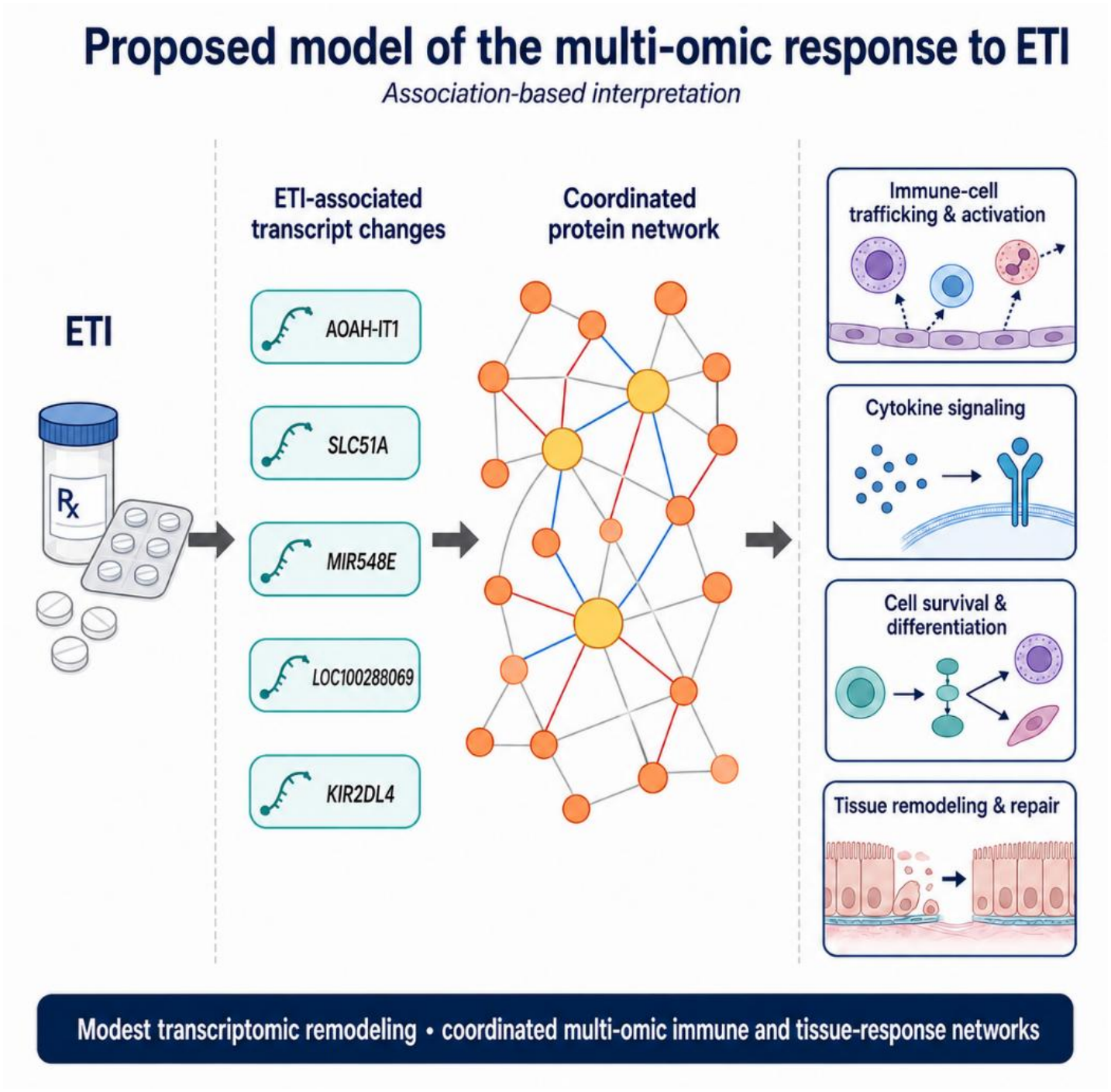
Proposed model of the coordinated multi-omic response associated with ETI therapy in pediatric cystic fibrosis. Oral elexacaftor/tezacaftor/ivacaftor (ETI) therapy was associated with differential expression of five transcripts—*AOAH-IT1, SLC51A, MIR548E, LOC100288069,* and *KIR2DL4*—that overlapped with gene nodes identified through DIABLO integration of paired transcriptomic and paired, previously published proteomic data. These transcripts were connected to a coordinated protein network enriched for immune-cell trafficking and activation, cytokine signaling, cell survival and differentiation, and tissue remodeling and repair. The model represents an association-based interpretation of the multi-omic findings and does not imply direct molecular interactions or causality.

## Discussion

Lung function and BMI z-score improved during the first three months of ETI in this pediatric CF cohort, even as global gene expression profiles showed substantial overlap across groups. The paired analysis nevertheless identified 52 differentially expressed genes, five of which were involved in an integrated transcript-protein network and correlated with plasma proteins involved in immune signaling and tissue remodeling. Yue *et al.* reported a similar pattern in nasal epithelium, where paired analysis detected changes in gene expression after ETI despite limited separation of the overall profiles^29^. Whereas Vladar *et al*. observed more extensive sinonasal transcriptional changes in adults at six months^30^. Our findings add an earlier, blood-based view of the response in children, when changes in individual transcripts were already detectable alongside clinical improvement.

In CF, immune and cell adhesion signatures differed from those of HC before treatment and at three months. Before ETI, CF samples showed higher enrichment of pathways related to phagocytosis, IL-4 and IL-10 signaling, and cell adhesion. After ETI, the broad immune and adhesion categories showed lower enrichment relative to HC. These findings align with the Modulate-CF study, which found that several circulating inflammatory markers declined by three months and that the measured serum cytokines reached HC levels by 24 months^14^. Our findings indicate that ETI’s impact is detectable at the earlier point, when lung function has already improved.

Individual transcripts illustrate two aspects of this early response. At three months, lower *IL36A* and *TNFRSF17* expression relative to HC pointed to differences in transcripts associated with innate cytokine signaling and B-lineage biology^31-33^. Within children with CF, *KIR2DL4* decreased while *GPR84* increased, showing that transcripts associated with natural killer cell and myeloid signaling changed in different directions^34,35^. Another study reported lower *STAT5A* and *STAT2* expressions at the same treatment interval^36^. Together, these observations suggest that early immune changes after ETI vary across genes and may reflect changes in cell proportions, expression within individual cell populations, or both.

The early response also involved cell-cycle regulation, metabolism, and RNA processing. Hampton et al. implicated DNA replication and proliferation genes in ETI-exposed airway epithelial cultures^37^. Saavedra et al. integrated circulating T-cell profiles with plasma metabolomics and identified metabolic changes in memory CD4⁺ T cells from adults after ETI^38^. The increases in *PLIN4* and *SLC51A* in our paired analysis complement these studies by identifying changes in genes involved in lipid-droplet biology and bile acid transport. We also observed increased RNA-processing enrichment in the paired analysis and higher *LDHD* expression relative to HC at three months. In a different compartment, Vladar *et al*. associated higher sinonasal *LDHD* expression and enrichment of RNA-processing and translation gene sets with less sinus opacification. They also found that sinonasal inflammatory and epithelial remodeling signatures followed different trajectories during ETI treatment^30^. These parallels identify related molecular features in blood and airway studies. Whether these findings track with airway or clinical outcomes remains to be established.

Integrating transcriptomics with matched plasma proteomics placed the early transcriptional changes in the context of circulating immune and tissue responses. Five transcripts (*AOAH-IT1*, *SLC51A*, *MIR548E*, *LOC100288069*, and *KIR2DL4*) met the paired differential-expression and fold-change criteria and were also selected by DIABLO. Their associated plasma proteins were enriched for leukocyte trafficking, cytokine signaling, immune cell differentiation, and tissue remodeling. IL-6 was a highlighted protein in the integrated network, providing a point of overlap with Casey *et al.*, who reported reductions in circulating IL-6, C-reactive protein, and soluble TNF receptor 1 after ETI in people with advanced CF lung disease^39^. Enrichment of NF-κB signaling also echoes our earlier analysis of the pediatric plasma proteomic dataset. Using a matched subset of those data, the present analysis identifies which transcripts covary with the circulating protein profiles^16^.

Capraro *et al.* observed lower MMP9 levels in circulating mononuclear cells and plasma among clinical responders to ETI, providing a precedent for examining a tissue-remodeling protein landscape across both blood compartments^40^. Our analysis extends that approach by identifying associations between transcripts and a broader set of plasma proteins linked to tissue remodeling. *MIR548E* illustrates how integration connects findings across analyses. Ideozu *et al.* reported differences in extracellular plasma microRNA abundance between people with CF and HC^41^. In our cohort, expression at the *MIR548E* locus was lower before ETI than in HC, increased in the paired comparison, and covaried with circulating proteins in the integrated network. Whether expression at this locus tracks with mature miR-548e abundance in plasma and the clinical significance of this finding remains to be determined.

Our study had several limitations. The absence of a concurrent untreated CF group limits attribution of longitudinal changes to ETI, and the three-month follow-up leaves their long-term durability uncertain. Bulk RNA sequencing limits our ability to distinguish shifts in cell proportions from changes in expression within specific cell types. The small, matched subset of six children with CF and six HC limits confidence in network stability, and the inflammatory focus of the cytokine panel may have shaped pathway enrichment. Network correlations describe covariance across samples. Whether transcript and protein changes track together within individual children or reflect airway processes remains unresolved. The exploratory IntLIM analyses were further limited by small subgroups and repeated observations without explicit participant-level modeling.

By integrating paired bulk RNA transcriptomics with matched plasma proteomics, this study identified five transcripts that changed within children with CF during the first three months of ETI and whose abundance covaried with circulating proteins involved in immune regulation and tissue remodeling. The proposed model summarizes these associations in the context of improved lung function and BMI z-score and continued differences in immune and cell adhesion signatures relative to HC (**Figure 6**). It defines specific transcript–protein pairs for independent validation and for testing whether their changes within individual children track with sustained clinical improvement.

