## Supplemental Data for "Multi-Omics Profiling Reveals Coordinated RNA–Protein Networks Following ETI Therapy in Pediatric Cystic Fibrosis"

### Supplemental Figures and Tables

#### Supplemental Table 1: Metadata

| Kopp Sample ID | Group | Age | Sex | Race | Pancreatic Insufficient | Pre-micro | Post-Micro | BMI z-score PRE | BMI z-score POST | PRE $FEV_1$ | POST $FEV_1$ | PEx a yr | Prior Modulator | Response |
|---|---|---|---|---|---|---|---|---|---|---|---|---|---|---|
| **HEALTHY CONTROL** | | | | | | | | | | | | | | |
| **HC Immune- 640** | HC | 22 | F | NW | | | | | | | | | | |
| **HC Immune 666** | HC | 25 | F | W | | | | | | | | | | |
| **HC Immune 710** | HC | 31 | F | W | | | | | | | | | | |
| **HC Immune 712** | HC | 21 | M | W | | | | | | | | | | |
| **HC Immune-528** | HC | 24 | F | W | | | | | | | | | | |
| **HC Immune-544** | HC | 23 | M | W | | | | | | | | | | |
| **HC Immune-556** | HC | 20 | M | W | | | | | | | | | | |
| **HC Immune-564** | HC | 26 | M | W | | | | | | | | | | |
| **HC Immune-614** | HC | 25 | M | W | | | | | | | | | | |
| **CF-PRE ETI** | | | | | | | | | | | | | | |
| **CF Immune-365 V1** | CF Pre | 28 | M | W | 1 | pa, mrsa | | 1.04 | | 98 | | 0 | 0 | 1 |
| **CF Immune-383 V1** | CF Pre | 15 | M | W | 1 | MRSA, scedosporium | | -0.12 | | 87 | | 0 | 0 | 1 |
| **CF Immune-391 V1** | CF Pre | 28 | M | W | 1 | MSSA | | -0.06 | | 116 | | 3 | 0 | 0 |
| **CF Immune-393 V1** | CF Pre | 18 | F | W | 1 | Pa | | -0.73 | | 87 | | 0 | 0 | 1 |
| **CF Immune-407 V1** | CF Pre | 10 | M | W | 1 | MRSA | | -0.1 | | 109 | | 3 | 1 | 1 |
| **CF Immune 415 V1** | CF Post | 28 | F | W | 1 | mssa | | 0.2 | | 91 | | 0 | 0 | 1 |
| **CF Immune-427 V1** | CF Pre | 9 | F | W | 0 | MSSA | | -1.2 | | 104 | | 0 | 0 | 1 |
| **CF Immune 429 V1** | CF Post | 10 | F | W | 1 | MSSA | | 0.83 | | 68 | | 0 | 1 | 0 |
| **CF Immune-435 V1** | CF Pre | 10 | F | W | 1 | MSSA | | 1.1 | | 82 | | 2 | 1 | 1 |
| **CF Immune 449 V1** | CF Pre | 11 | F | W | 1 | MSSA | | 0.83 | | 89 | | 0 | 1 | 1 |
| **CF Immune-457 V1** | CF Pre | 12 | F | W | 1 | MSSA | | 0.82 | | 90 | | 1 | 0 | 0 |
| **CF Immune 465 V1** | CF Pre | 11 | M | W | 1 | MSSA | | 0.48 | | 86 | | 0 | 1 | 0 |
| **CF Immune-469 V1** | CF Pre | 15 | M | W | 1 | MSSA | | -0.16 | | 96 | | 0 | 0 | 1 |
| **CF Immune 479 V1** | CF Pre | 7 | F | W | 1 | MSSA | | 0.61 | | 85 | | 0 | 0 | 0 |
| **CF Immune-481 V1** | CF Post | 10 | M | W | 1 | MSSA | | 0.44 | | 109 | | 0 | 0 | 0 |
| **CF Immune-483 V1** | CF Post | 9 | F | W | 1 | none | | 0.2 | | 128 | | 0 | 0 | 0 |
| **CF-POST ETI** | | | | | | | | | | | | | | |
| **CF Immune-365 V2** | CF Pre | 28 | M | W | 1 | | pa, mrsa | | 1.04 | | 98 | 0 | 0 | 1 |
| **CF Immune-383 V2** | CF Post | 15 | M | W | 1 | | MRSA, scedosporium | | 0.23 | | 98 | 1 | 0 | 1 |
| **CF Immune-391 V2** | CF Post | 28 | M | W | 1 | | MSSA | | 0.19 | | 123 | 0 | 0 | 0 |
| **CF Immune-393 V2** | CF Pre | 18 | F | W | 1 | | Pa | | -0.73 | | 87 | 0 | 0 | 1 |
| **CF Immune-407 V2** | CF Post | 10 | M | W | 1 | | mrsa | | 0.3 | | 120 | 3 | 1 | 1 |
| **CF Immune 415 V2** | CF Post | 28 | F | W | 1 | | mssa | | 0.2 | | 91 | 1 | 0 | 1 |
| **CF Immune-427 V2** | CF Post | 9 | F | W | 0 | | MSSA | | -1 | | 117 | 0 | 0 | 1 |
| **CF Immune 429 V2** | CF Post | 10 | F | W | 1 | | MSSA | | 0.83 | | 68 | 0 | 1 | 0 |
| **CF Immune-435 V2** | CF Post | 10 | F | W | 1 | | MSSA | | 1.1 | | 100 | 0 | 1 | 1 |
| **CF Immune 449 V2** | CF Post | 11 | F | W | 1 | | MSSA | | 1.07 | | 98 | 0 | 1 | 1 |
| **CF Immune-457 V2** | CF Pre | 12 | F | W | 1 | | MSSA | | 0.82 | | 90 | 2.5 | 0 | 0 |
| **CF Immune 465 V2** | CF Pre | 11 | M | W | 1 | | MSSA | | 0.48 | | 86 | 0 | 1 | 0 |
| **CF Immune-469 V2** | CF Post | 15 | M | W | 1 | | MSSA | | 0.23 | | 112 | 0 | 0 | 1 |
| **CF Immune 479 V2** | CF Post | 7 | F | W | 1 | | MSSA | | 0.63 | | 91 | 0 | 0 | 0 |
| **CF Immune-481 V2** | CF Post | 10 | M | W | 1 | | MSSA | | 0.44 | | 109 | 0 | 0 | 0 |
| **CF Immune-483 V2** | CF Post | 9 | F | W | 1 | | none | | 0.2 | | 128 | 0 | 0 | 0 |

### Supplemental Figures and Tables

#### Supplemental Table 2: Differential Expression

| Healthy Control vs CF Pre-ETI | | | | | | |
|---|---|---|---|---|---|---|
| **EntrezID** | **logFC** | **P.Value** | **adj.P.Val** | **log10** | **Symbols** | **Name** |
| 100313921 | -1.9238 | 3.28E-05 | -0.04174 | 1.379458 | MIR548E | microRNA 548e |
| 100505678 | -1.6858 | 3.09E-05 | -0.04174 | 1.379458 | STARD4-AS1 | STARD4 antisense RNA 1 |
| 11279 | -1.0095 | 1.12E-05 | -0.02209 | 1.655804 | KLF8 | Kruppel like factor 8 |
| 286103 | -0.98792 | 1.02E-05 | -0.02209 | 1.655804 | ZNF252P-AS1 | ZNF252P antisense RNA 1 |
| 123 | 0.6467 | 1.53E-05 | -0.02479 | 1.605776 | PLIN2 | perilipin 2 |
| 8476 | 0.80413 | 3.32E-07 | -0.00408 | 2.389276 | CDC42BPA | CDC42 binding protein kinase alpha |
| 91442 | 0.81673 | 1.24E-05 | -0.02209 | 1.655804 | FAAP24 | FA core complex associated protein 24 |
| 54541 | 0.87536 | 3.48E-06 | -0.0124 | 1.906438 | DDIT4 | DNA damage inducible transcript 4 |
| 3386 | 0.90217 | 1.84E-06 | -0.00821 | 2.085667 | ICAM4 | intercellular adhesion molecule 4 (Landsteiner-Wiener blood group) |
| 128178 | 0.95771 | 1.54E-06 | -0.00821 | 2.085667 | EDARADD | EDAR associated death domain |
| 147700 | 1.646 | 4.58E-07 | -0.00408 | 2.389276 | KLC3 | kinesin light chain 3 |
| 3486 | 1.6843 | 3.09E-05 | -0.04174 | 1.379458 | IGFBP3 | insulin like growth factor binding protein 3 |
| 400668 | 1.7209 | 9.52E-06 | -0.02209 | 1.655804 | PRSS57 | serine protease 57 |
| 8277 | 1.7542 | 1.11E-05 | -0.02209 | 1.655804 | TKTL1 | transketolase like 1 |
| **Healthy Control vs CF Post-ETI** | | | | | | |
| **EntrezID** | **logFC** | **P.Value** | **adj.P.Val** | **Log10** | **Symbols** | **Name** |
| 27179 | 4.416 | 2.85E-06 | 0.008679 | 2.061535 | IL36A | interleukin 36 alpha |
| 90625 | 3.4363 | 7.14E-08 | 0.001304 | 2.884689 | ERVH48-1 | endogenous retrovirus group 48 member 1 |
| 608 | 1.5011 | 2.76E-05 | 0.028021 | 1.552516 | TNFRSF17 | TNF receptor superfamily member 17 |
| 9957 | 1.4519 | 3.41E-05 | 0.031003 | 1.508596 | HS3ST1 | heparan sulfate-glucosamine 3-sulfotransferase 1 |
| 605 | 1.0508 | 3.83E-05 | 0.03183 | 1.497163 | BCL7A | BAF chromatin remodeling complex subunit BCL7A |
| 79368 | 1.0438 | 1.33E-06 | 0.006092 | 2.215219 | FCRL2 | Fc receptor like 2 |
| 84824 | 0.97269 | 1.96E-07 | 0.001791 | 2.74688 | FCRLA | Fc receptor like A |
| 5079 | 0.9673 | 3.25E-05 | 0.031003 | 1.508596 | PAX5 | paired box 5 |
| 971 | 0.95303 | 1.01E-05 | 0.018183 | 1.740334 | CD72 | CD72 molecule |
| 973 | 0.89073 | 2.72E-05 | 0.028021 | 1.552516 | CD79A | CD79a molecule |
| 930 | 0.87777 | 1.01E-05 | 0.018183 | 1.740334 | CD19 | CD19 molecule |
| 55536 | 0.86424 | 3.72E-06 | 0.009435 | 2.025267 | CDCA7L | cell division cycle associated 7 like |
| 29760 | 0.85558 | 2.19E-06 | 0.007989 | 2.097491 | BLNK | B cell linker |
| 3112 | 0.84975 | 1.76E-05 | 0.022965 | 1.638934 | HLA-DOB | "major histocompatibility complex, class II, DO beta" |
| 165 | 0.84044 | 6.72E-05 | 0.047221 | 1.325865 | AEBP1 | AE binding protein 1 |
| 1875 | 0.83726 | 2.20E-05 | 0.026824 | 1.571476 | E2F5 | E2F transcription factor 5 |
| 933 | 0.81216 | 5.20E-05 | 0.037982 | 1.420422 | CD22 | CD22 molecule |
| 6689 | 0.77081 | 1.33E-05 | 0.018639 | 1.729577 | SPIB | Spi-B transcription factor |
| 5026 | 0.70498 | 1.11E-06 | 0.006092 | 2.215219 | P2RX5 | purinergic receptor P2X 5 |
| 27314 | 0.68207 | 4.63E-05 | 0.035212 | 1.453309 | RAB30 | "RAB30, member RAS oncogene family" |
| 84159 | 0.55009 | 2.62E-05 | 0.028021 | 1.552516 | ARID5B | AT-rich interaction domain 5B |
| 84225 | -1.0608 | 3.56E-05 | 0.031003 | 1.508596 | ZMYND15 | zinc finger MYND-type containing 15 |
| 197257 | -1.3177 | 4.37E-05 | 0.03469 | 1.459796 | LDHD | lactate dehydrogenase D |
| 147700 | -1.697 | 4.13E-06 | 0.009435 | 2.025267 | KLC3 | kinesin light chain 3 |
| 7162 | -2.253 | 1.10E-05 | 0.018183 | 1.740334 | TPBG | trophoblast glycoprotein |
| 54810 | -3.5141 | 1.24E-05 | 0.018639 | 1.729577 | GIPC2 | GIPC PDZ domain containing family member 2 |
| **CF Pre-ETI vs CF Post-ETI** | | | | | | |
| **EntrezID** | **logFC** | **P.Value** | **adj.P.Val** | **log10** | **Symbols** | **Name** |
| 3805 | 1.339 | 4.22E-06 | 0.025749 | 1.58924 | KIR2DL4 | "killer cell immunoglobulin like receptor, two Ig domains and long cytoplasmic tail 4" |
| 91687 | 0.86801 | 6.60E-05 | 0.038711 | 1.412166 | CENPL | centromere protein L |
| 2237 | 0.56066 | 4.87E-05 | 0.03568 | 1.447575 | FEN1 | flap structure-specific endonuclease 1 |
| 1235 | 0.45232 | 6.91E-05 | 0.038711 | 1.412166 | CCR6 | C-C motif chemokine receptor 6 |
| 79102 | 0.42861 | 0.000114 | 0.044234 | 1.354244 | RNF26 | ring finger protein 26 |
| 23568 | 0.35207 | 2.60E-05 | 0.035183 | 1.453667 | ARL2BP | ADP ribosylation factor like GTPase 2 binding protein |
| 2971 | 0.32915 | 9.42E-05 | 0.043131 | 1.36521 | GTF3A | general transcription factor IIIA |
| 2339 | 0.32334 | 7.30E-05 | 0.038711 | 1.412166 | FNTA | "farnesyltransferase, CAAX box, alpha" |
| 10946 | 0.32009 | 0.000107 | 0.043863 | 1.357902 | SF3A3 | splicing factor 3a subunit 3 |
| 5134 | 0.31731 | 2.51E-05 | 0.035183 | 1.453667 | PDCD2 | programmed cell death 2 |
| 5096 | 0.31612 | 3.92E-05 | 0.035183 | 1.453667 | PCCB | propionyl-CoA carboxylase subunit beta |
| 11171 | 0.2995 | 0.000126 | 0.046279 | 1.334616 | STRAP | serine/threonine kinase receptor associated protein |
| 5160 | 0.26261 | 8.47E-05 | 0.0408 | 1.38934 | PDHA1 | pyruvate dehydrogenase E1 subunit alpha 1 |
| 10658 | -0.27888 | 0.000107 | 0.043863 | 1.357902 | CELF1 | CUGBP Elav-like family member 1 |
| 65123 | -0.37328 | 4.21E-05 | 0.035183 | 1.453667 | INTS3 | integrator complex subunit 3 |
| 200765 | -0.41107 | 0.000108 | 0.043863 | 1.357902 | TIGD1 | tigger transposable element derived 1 |
| 8844 | -0.48841 | 6.19E-06 | 0.028349 | 1.547462 | KSR1 | kinase suppressor of ras 1 |
| 64780 | -0.49562 | 2.30E-05 | 0.035183 | 1.453667 | MICAL1 | "microtubule associated monooxygenase, calponin and LIM domain containing 1" |
| 22992 | -0.50221 | 4.24E-05 | 0.035183 | 1.453667 | KDM2A | lysine demethylase 2A |
| 153684 | -0.50482 | 2.71E-05 | 0.035183 | 1.453667 | LOC153684 | uncharacterized LOC153684 |
| 158830 | -0.53921 | 0.000113 | 0.044234 | 1.354244 | CXorf65 | chromosome X open reading frame 65 |
| 23053 | -0.54048 | 7.22E-05 | 0.038711 | 1.412166 | ZSWIM8 | zinc finger SWIM-type containing 8 |
| 80256 | -0.55904 | 3.52E-05 | 0.035183 | 1.453667 | FAM214B | family with sequence similarity 214 member B |
| 100289230 | -0.5684 | 3.69E-05 | 0.035183 | 1.453667 | LOC100289230 | uncharacterized LOC100289230 |
| 9064 | -0.60421 | 4.20E-06 | 0.025749 | 1.58924 | MAP3K6 | mitogen-activated protein kinase kinase kinase 6 |
| 57654 | -0.6069 | 5.15E-05 | 0.036142 | 1.441988 | UVSSA | UV stimulated scaffold protein A |
| 100216545 | -0.61213 | 1.72E-05 | 0.035183 | 1.453667 | KMT2E-AS1 | KMT2E antisense RNA 1 |
| 283876 | -0.63419 | 4.76E-05 | 0.03568 | 1.447575 | LINC00921 | long intergenic non-protein coding RNA 921 |
| 23315 | -0.68809 | 3.50E-05 | 0.035183 | 1.453667 | SLC9A8 | solute carrier family 9 member A8 |
| 26140 | -0.74183 | 1.00E-07 | 0.001838 | 2.735749 | TTLL3 | tubulin tyrosine ligase like 3 |
| 3687 | -0.82516 | 3.03E-05 | 0.035183 | 1.453667 | ITGAX | integrin subunit alpha X |
| 283131 | -0.8634 | 4.42E-05 | 0.035183 | 1.453667 | NEAT1 | nuclear paraspeckle assembly transcript 1 |
| 728558 | -0.94183 | 3.45E-05 | 0.035183 | 1.453667 | ENTPD1-AS1 | ENTPD1 antisense RNA 1 |
| 84225 | -0.94293 | 4.41E-05 | 0.035183 | 1.453667 | ZMYND15 | zinc finger MYND-type containing 15 |
| 100506866 | -0.96098 | 3.48E-05 | 0.035183 | 1.453667 | TTN-AS1 | TTN antisense RNA 1 |
| 3753 | -0.97243 | 0.000105 | 0.043863 | 1.357902 | KCNE1 | potassium voltage-gated channel subfamily E regulatory subunit 1 |
| 7706 | -0.99051 | 0.000136 | 0.048715 | 1.312337 | TRIM25 | tripartite motif containing 25 |
| 731275 | -0.99909 | 8.89E-05 | 0.041725 | 1.379604 | LINC01347 | long intergenic non-protein coding RNA 1347 |
| 574406 | -1.0389 | 0.00012 | 0.04469 | 1.34979 | ADAMTSL4-AS1 | ADAMTSL4 antisense RNA 1 |
| 51314 | -1.0781 | 6.91E-05 | 0.038711 | 1.412166 | NME8 | NME/NM23 family member 8 |
| 55200 | -1.1308 | 0.000104 | 0.043863 | 1.357902 | PLEKHG6 | pleckstrin homology and RhoGEF domain containing G6 |
| 101926933 | -1.1646 | 0.000142 | 0.049966 | 1.301325 | LOC101926933 | uncharacterized LOC101926933 |
| 83463 | -1.2027 | 7.69E-05 | 0.038711 | 1.412166 | MXD3 | MAX dimerization protein 3 |
| 100996541 | -1.2234 | 7.62E-05 | 0.038711 | 1.412166 | FAM157C | family with sequence similarity 157 member C |
| 23001 | -1.2521 | 0.000118 | 0.04469 | 1.34979 | WDFY3 | WD repeat and FYVE domain containing 3 |
| 100288069 | -1.3101 | 1.76E-05 | 0.035183 | 1.453667 | LOC100288069 | uncharacterized LOC100288069 |
| 729359 | -1.4283 | 5.61E-05 | 0.036725 | 1.435038 | PLIN4 | perilipin 4 |
| 200931 | -1.509 | 5.33E-05 | 0.036142 | 1.441988 | SLC51A | solute carrier family 51 subunit alpha |
| 100128682 | -1.544 | 6.12E-05 | 0.038661 | 1.412727 | LINC01531 | long intergenic non-protein coding RNA 1531 |
| 100874264 | -1.5467 | 7.82E-05 | 0.038711 | 1.412166 | AOAH-IT1 | AOAH intronic transcript 1 |
| 53831 | -1.8635 | 1.72E-05 | 0.035183 | 1.453667 | GPR84 | G protein-coupled receptor 84 |
| 100313921 | -2.0851 | 2.40E-05 | 0.035183 | 1.453667 | MIR548E | microRNA 548e |

### Supplemental Figures and Tables

#### Supplemental Table 3: GO Functional Pathway Analysis

| Pathway | Total | Hits | Pval | FDR | Enrichment |
| --- | --- | --- | --- | --- | --- |
| **GO Biological Pathway** | | | | | |
| cytokine activity | 220 | 29 | 4.35E-36 | 1.69E-33 | 32.772 |
| cytokine receptor binding | 266 | 24 | 1.56E-25 | 3.02E-23 | 22.520 |
| receptor binding | 1590 | 36 | 2.24E-18 | 2.90E-16 | 15.538 |
| chemokine activity | 50 | 10 | 1.44E-14 | 1.39E-12 | 11.857 |
| growth factor activity | 170 | 13 | 4.90E-13 | 3.80E-11 | 10.420 |
| chemokine receptor binding | 75 | 10 | 1.06E-12 | 6.88E-11 | 10.162 |
| G-protein coupled receptor binding | 232 | 11 | 5.89E-09 | 3.27E-07 | 6.485 |
| copper ion binding | 65 | 4 | 2.04E-04 | 0.01 | 2.005 |
| cytokine receptor activity | 106 | 4 | 0.001 | 0.051 | 1.296 |
| cytokine receptor activity | 106 | 4 | 0.001 | 0.051 | 1.296 |
| positive regulation of transcription, DNA-dependent | 1260 | 12 | 0.009 | 0.332 | 0.479 |
| heparin binding | 130 | 3 | 0.021 | 0.667 | 0.176 |
| glycosaminoglycan binding | 178 | 3 | 0.046 | 1.000 | 0.000 |
| Rho guanyl-nucleotide exchange factor activity | 78 | 2 | 0.048 | 1.000 | 0.000 |
| **GO Molecuar Function** | | | | | |
| copper ion binding | 65 | 4 | 2.04E-04 | 0.010 | 2.005 |
| cytokine receptor activity | 106 | 4 | 0.001 | 0.051 | 1.296 |
| cytokine receptor activity | 106 | 4 | 0.001 | 0.051 | 1.296 |
| positive regulation of transcription, DNA-dependent | 1258 | 12 | 0.009 | 0.332 | 0.479 |
| heparin binding | 130 | 3 | 0.021 | 0.667 | 0.176 |
| glycosaminoglycan binding | 178 | 3 | 0.046 | 1.000 | 0.000 |
| Rho guanyl-nucleotide exchange factor activity | 78 | 2 | 0.048 | 1.000 | 0.000 |
| pattern binding | 17 | 1 | 0.074 | 1.000 | 0.000 |
| polysaccharide binding | 17 | 1 | 0.074 | 1.000 | 0.000 |
| serine-type endopeptidase inhibitor activity | 107 | 2 | 0.083 | 1.000 | 0.000 |
| **GO Cell Component** | | | | | |
| plasma membrane part | 2315 | 19 | 0.001 | 0.045 | 1.343 |
| receptor complex | 189 | 4 | 0.007 | 0.215 | 0.668 |
| integral to plasma membrane | 1270 | 11 | 0.011 | 0.299 | 0.524 |
| intrinsic to plasma membrane | 1323 | 11 | 0.014 | 0.354 | 0.451 |
| plasma membrane | 5499 | 29 | 0.041 | 0.921 | 0.036 |
| intrinsic to membrane | 5764 | 28 | 0.113 | 1.000 | 0.000 |
| perinuclear region of cytoplasm | 475 | 4 | 0.119 | 1.000 | 0.000 |
| integral to membrane | 5591 | 27 | 0.128 | 1.000 | 0.000 |
| basolateral plasma membrane | 162 | 2 | 0.135 | 1.000 | 0.000 |
| spindle microtubule | 43 | 1 | 0.157 | 1.000 | 0.000 |

### Supplemental Figures and Tables

#### Supplemental Figure 1

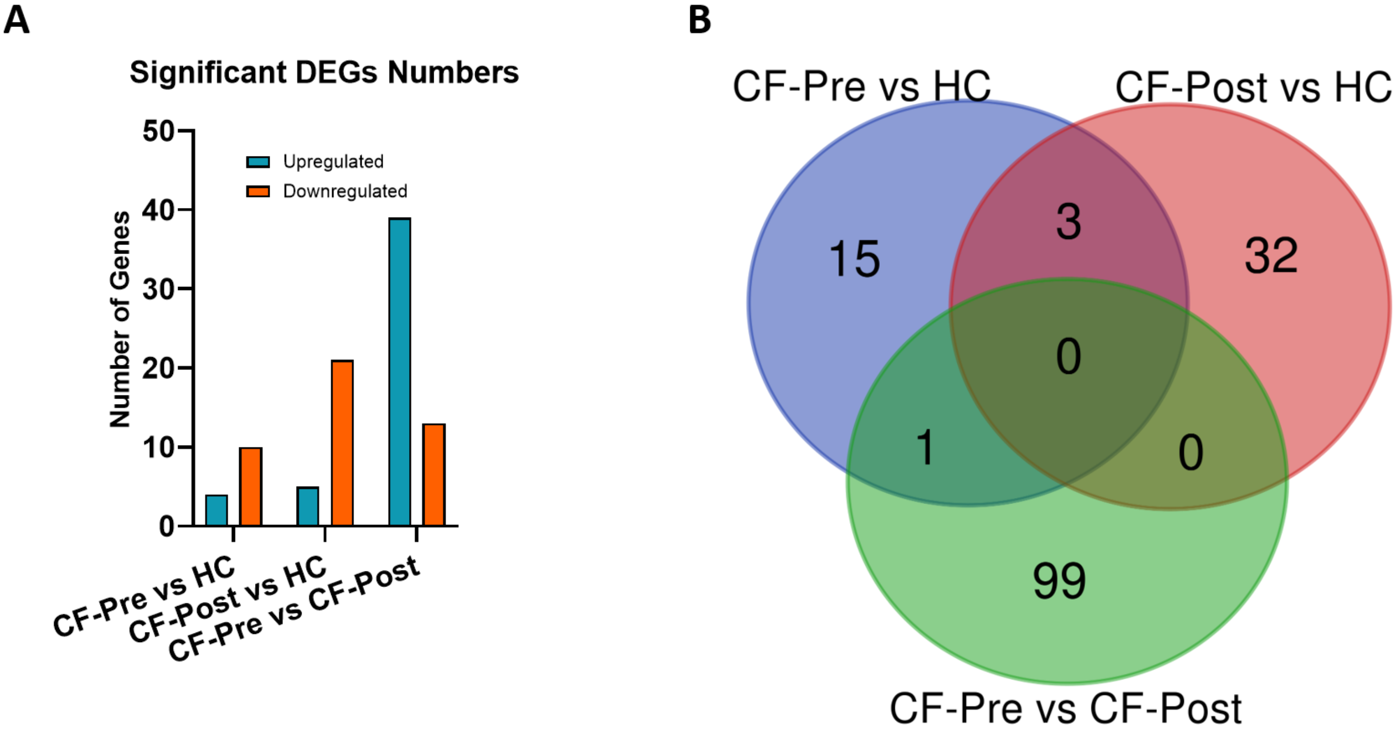

**Supplemental Figure 1. Differential expressed genes distribution.** The bar graph (**A**) summarizes the numbers of upregulated and downregulated genes identified for each subset comparison. The Venn diagram (**B**) displays the overlap among the sets of significant differentially expressed genes identified in the three comparisons.

### Supplemental Figures and Tables

#### Supplemental Figure 2. Functional Pathways Analysis (GO Biological Processes)

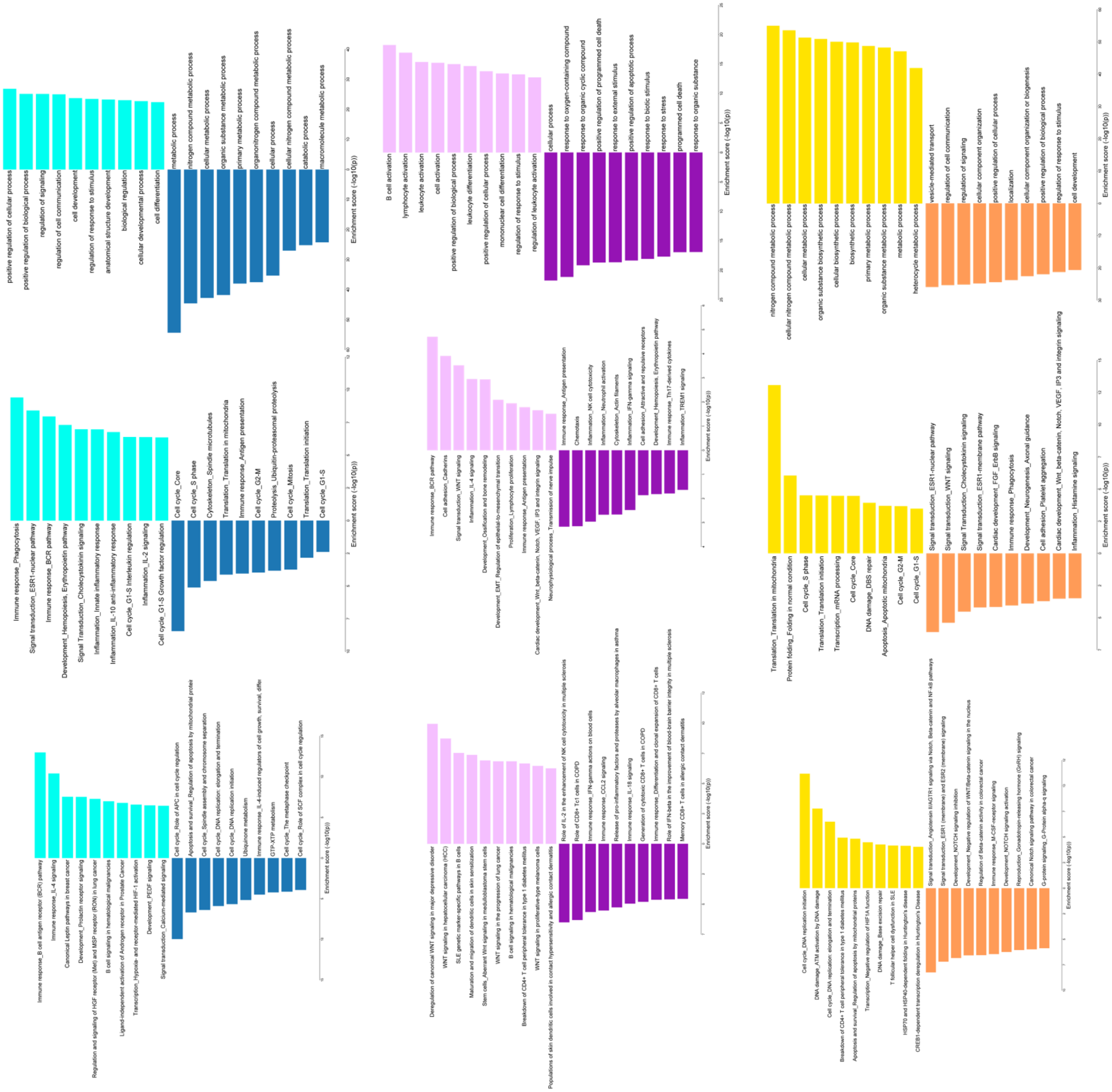

### Supplemental Figures and Tables

#### Supplemental Figure 3. Functional Pathways Analysis (REACTOME)

##### HC/Pre

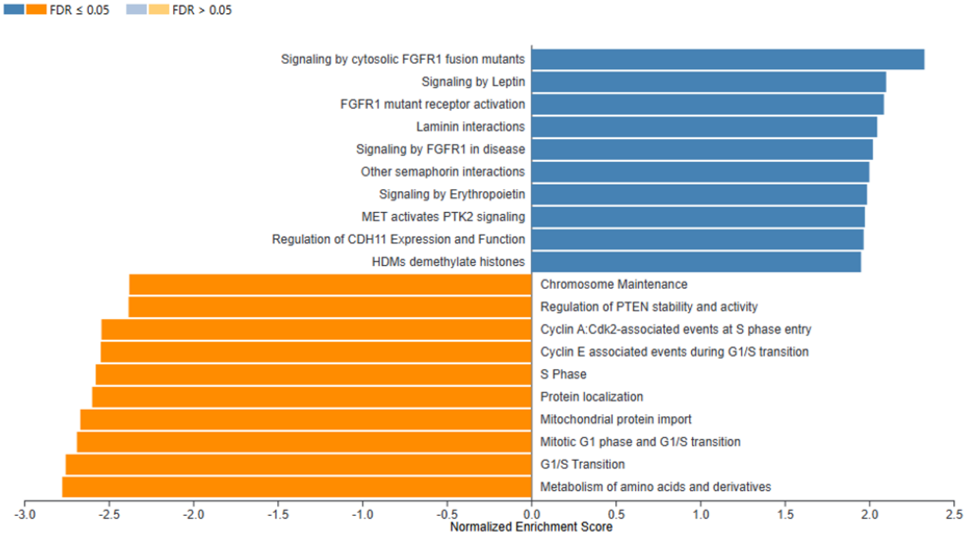

##### HC/Post

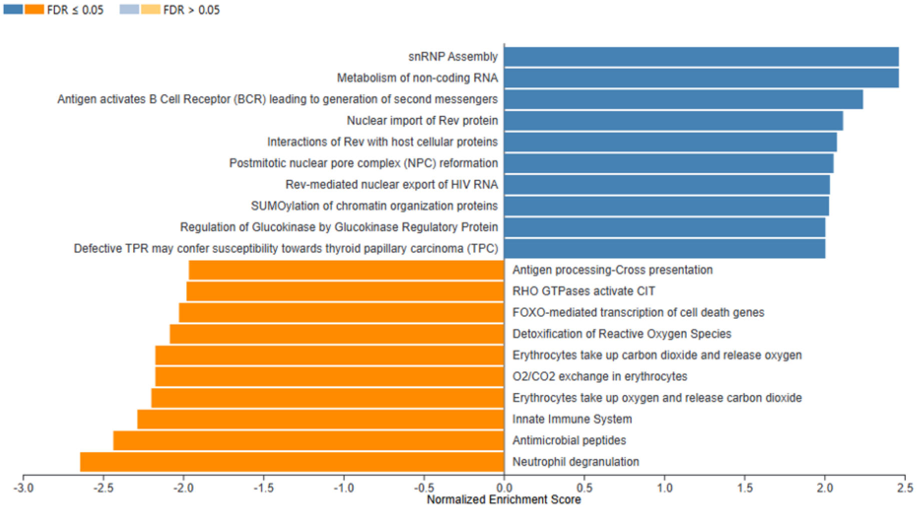

##### Pre/Post

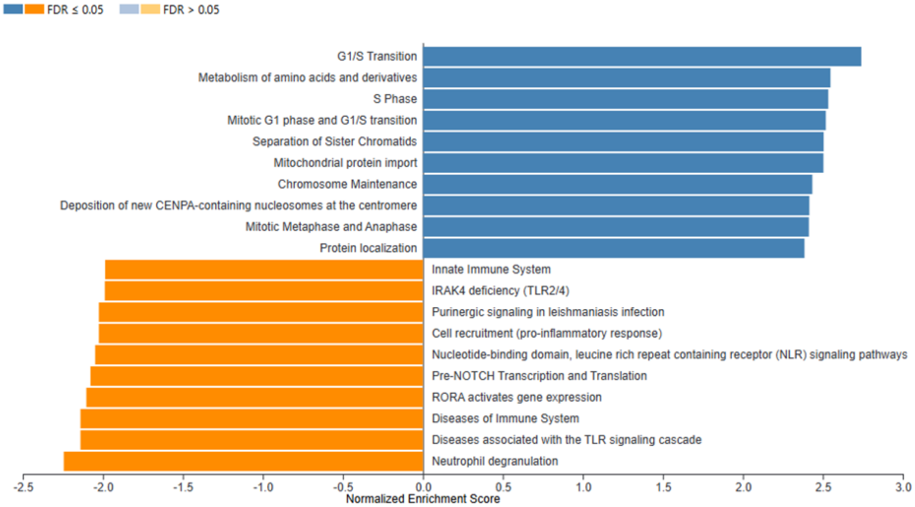

### Supplemental Figures and Tables

#### Supplemental Figure 4. Exploratory condition-dependent transcript–protein interactions

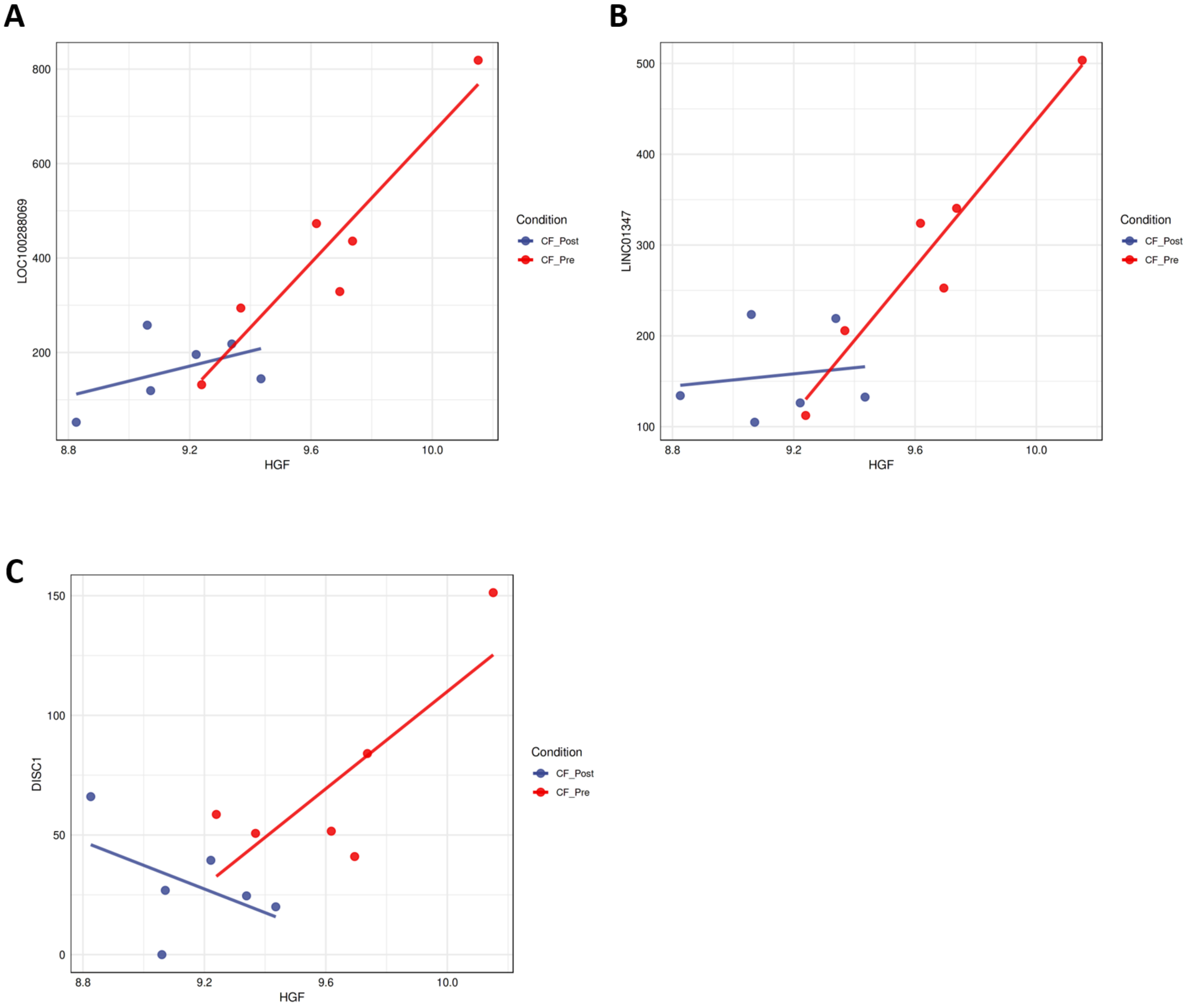

### Supplemental Figures and Tables

#### Supplemental Figure 5. Exploratory sweat chloride-associated transcript–protein interactions non-adjusted for treatment condition

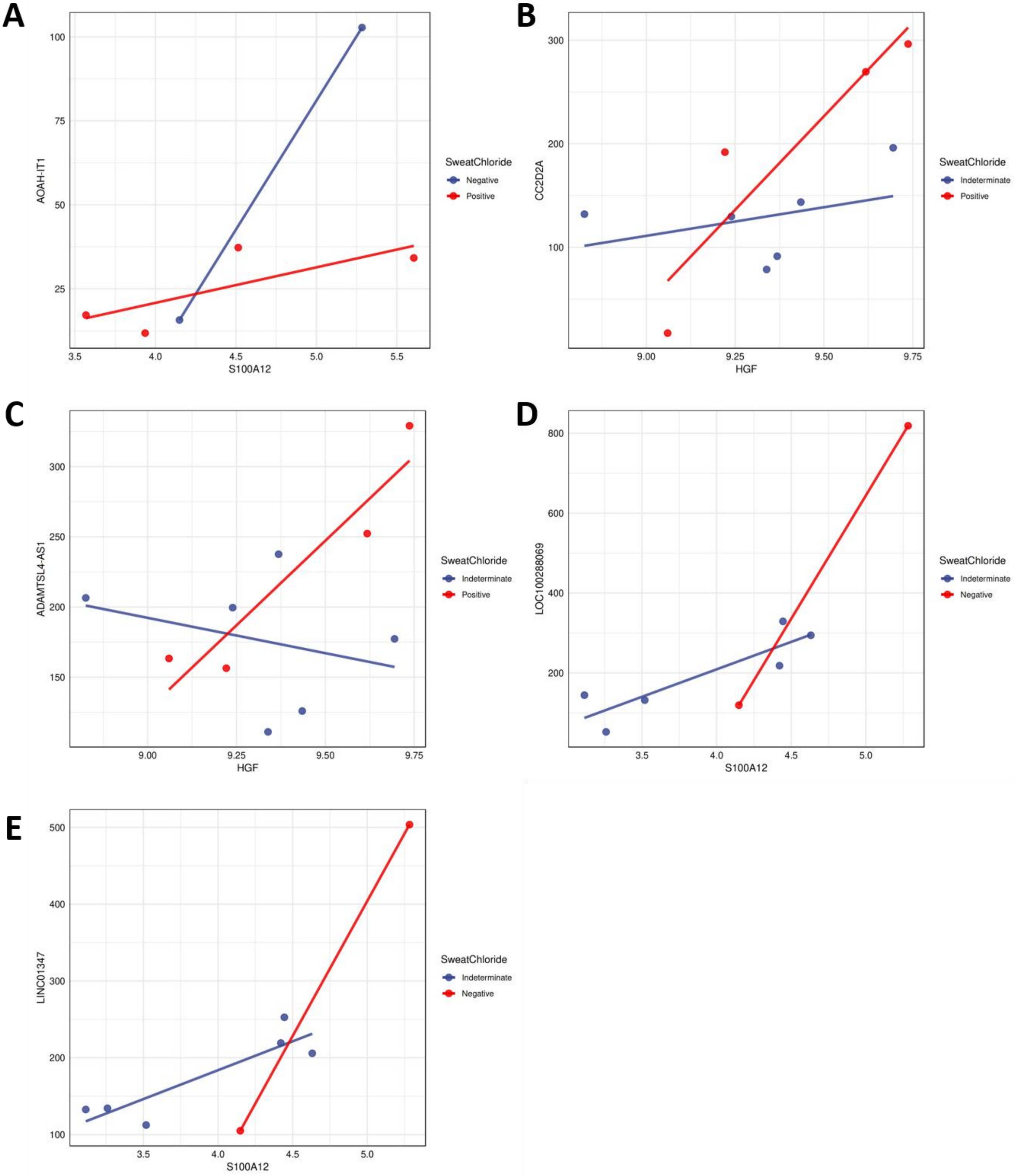

### Supplemental Figures and Tables

#### Supplemental Figure 6. Exploratory sweat chloride-associated transcript–protein interactions adjusted for condition.

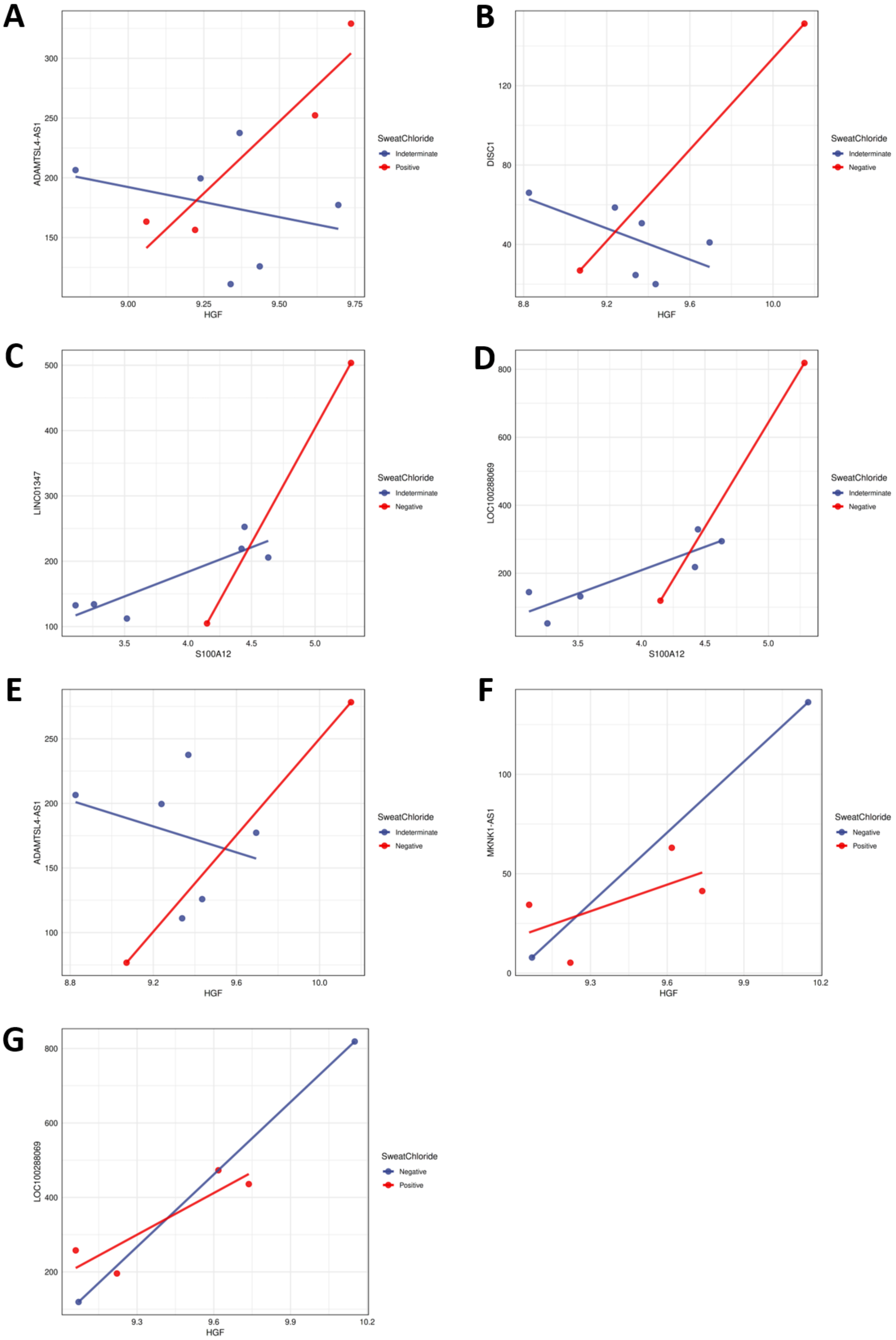
